# *APOE3* Christchurch Promotes a Protective Microglial State Through Enhanced Lysosomal Function

**DOI:** 10.64898/2026.12.02.770954

**Authors:** Amira Affaneh, Kiana Angela Macharia, Rui Zhang, Jacob Marsh, Ana-Caroline Raulin, Emma Starr, David M. Holtzman, Takahisa Kanekiyo, Celeste M. Karch

## Abstract

Protective human genetic variants provide an opportunity to identify cellular mechanisms that promote resilience to disease. Here, we used two independent human iPSC backgrounds with CRISPR-generated isogenic homozygous *APOE3* Christchurch (*APOE3*Ch; R136S) lines to define how this Alzheimer’s disease-protective variant alters microglial function. *APOE3*Ch induced a distinct microglial transcriptional state and increased processing of myelin and aggregated tau into acidic compartments without increasing Aβ uptake. Unexpectedly, enhanced cargo processing occurred despite reduced LAMP1 abundance and fewer, smaller LAMP1-positive structures. Instead, *APOE3*Ch microglia exhibited increased lysosomal proteolysis, cathepsin B activity, and mature CTSB and CTSD without detectable changes in lysosomal acidification, revealing a dissociation between lysosomal compartment size and degradative competence. *APOE3*Ch also altered autophagy-associated lysosomal convergence and lipid storage, with fewer lipid droplets at baseline and reduced neutral-lipid accumulation and droplet expansion following lipid challenge. Connectivity mapping identified bexarotene and tranylcypromine, which increased lysosomal proteolysis and tau processing in *APOE3* microglia. Together, these findings identify enhanced microglial degradative competence as a cell-autonomous feature of *APOE3*Ch and demonstrate that selected components of this state can be pharmacologically induced.

## Introduction

Apolipoprotein E (APOE), a major lipid transporter in the central nervous system, is the strongest common genetic risk factor for late-onset Alzheimer’s disease (AD) ^1–3^. While *APOE4* substantially increases disease risk, protective *APOE* variants provide a complementary opportunity to identify mechanisms that promote resilience to AD pathology ^4,5^. The *APOE3*-Christchurch (*APOE3*Ch) variant present in a homozygous state emerged as a particularly compelling example following its identification in an individual carrying the pathogenic *PSEN1* E280A mutation who remained cognitively normal for decades beyond the expected age at onset despite extensive cerebral amyloid accumulation and limited tau pathology ^6^. *APOE3*Ch results from an arginine-to-serine substitution at residue 136 (R136S) within the APOE receptor-binding region, a domain important for interactions with cell-surface receptors and heparan sulfate proteoglycans (HSPGs) ^7^. *APOE3*Ch exhibits reduced interactions with HSPGs, providing a potential mechanistic link between altered APOE receptor binding and reduced cellular uptake or propagation of pathogenic tau species ^8–11^. However, the cellular pathways through which *APOE3*Ch promotes resilience remain incompletely defined. Defining these mechanisms may reveal biological processes that can be leveraged therapeutically to reproduce protective *APOE* functions.

Microglia are particularly well positioned to mediate the effects of *APOE* in the brain because they dynamically regulate *APOE* expression in response to injury and neurodegenerative pathology ^12–14^. Microglia, the resident immune cells of the brain, undergo substantial transcriptional and functional remodeling during aging and neurodegeneration in response to changes in the surrounding tissue environment. While *APOE* expression is relatively low in homeostatic microglia, *APOE* increases in disease-associated states characterized by altered lipid metabolism, phagocytosis, antigen presentation, and lysosomal function ^15–17^. These responses are closely linked to the TREM2-APOE axis, which coordinates microglial responses to extracellular lipids, myelin debris, and aggregated proteins ^18,19^. *APOE* genotype can further shape these responses, influencing microglial activation states, lipid accumulation, and interactions with amyloid and tau pathology ^20,21^. Importantly, microglial states are not uniformly beneficial or detrimental ^22–24^; individual transcriptional programs can support clearance and tissue repair while simultaneously promoting inflammatory or maladaptive responses ^25–27^. Therefore, rather than broadly suppressing microglial activity, protective *APOE* variants may confer resilience by selectively preserving or enhancing beneficial microglial functions while limiting maladaptive responses.

Through the engulfment of debris, dying neurons, lipids, and pathogenic protein aggregates, microglia play a central role in clearing AD-related pathology ^12,21,28^. Engulfment alone, however, is insufficient. Internalized cargo must be efficiently trafficked to and degraded within the endolysosomal system to prevent intracellular accumulation and secondary cellular stress ^29–31^. Lysosomal dysfunction is increasingly recognized as an important feature of AD-associated microglia and can impair the processing of amyloid, tau, and other substrates while contributing to persistent inflammatory and dysfunctional states ^32–36^. Lysosomal function itself can shape microglial identity, with lysosomal stress driving disease-associated transcriptional and epigenetic programs in microglia ^37^. Lysosomal degradation is also tightly coupled to lipid homeostasis ^38,39^. Microglia are repeatedly challenged with lipid-rich substrates, including myelin debris and membranes from degenerating cells, requiring coordinated uptake, storage, redistribution, and degradation of intracellular lipids ^40–42^. When these processes become inefficient, neutral lipids can accumulate within lipid droplets, a phenotype associated with impaired phagocytosis, altered inflammatory responses, and reduced cellular fitness in disease-associated microglia ^15,43–45^. Thus, lysosomal function and lipid metabolism represent interconnected determinants of microglia response to neurodegeneration ^46–48^. In previous studies using *APOE3*Ch knock-in mice, we found that *APOE3*Ch had little effect on amyloid pathology but markedly reduced AD-tau seeding and spread ^49^. Microglia in *APOE3*Ch mice also showed increased reactivity around amyloid plaques, and bone marrow-derived macrophages from these animals exhibited greater uptake and degradation of aggregated tau. These findings suggest that *APOE3*Ch may alter innate immune cell responses to pathological cargo. However, whether *APOE3*Ch intrinsically reprograms human microglial lysosomal function, cargo processing, degradative capacity, and lipid homeostasis remains poorly understood.

Here, we used two independent *APOE3* induced pluripotent stem cell (iPSC) backgrounds and their CRISPR/Cas9-engineered isogenic lines homozygous for *APOE3*Ch to define the cell-autonomous consequences of this protective variant in human microglia. We integrated transcriptional profiling with functional studies of cargo handling, endolysosomal biology, and lipid storage to determine how *APOE3*Ch alters pathways central to microglial responses to proteotoxic and metabolic stress. We further used the *APOE3*Ch transcriptional signature to identify pharmacologic perturbations predicted to reproduce features of this protective state and tested prioritized compounds directly in *APOE3* microglia. This approach links a rare protective human variant to specific microglial processes and provides a framework for determining whether features of genetically encoded resilience can be therapeutically engaged in cells lacking the variant.

## Results

### APOE3 Christchurch shifts human microglia toward a distinct transcriptional state

To define the effects of the protective *APOE3*Ch variant on human microglia, we used two independent *APOE3* iPSC lines, derived from one male and one female donor. Isogenic lines homozygous for *APOE3*Ch were generated from each donor using CRISPR/Cas9 genome editing (**Figure 1A, Supplemental Table 1**). Following confirmation of pluripotency and genomic integrity (**Supplemental Figure 1**), *APOE33* (E3) and *APOE3*Ch (E3Ch) iPSCs were differentiated into microglia (iMG) though hematopoietic cells (HPCs) using an established growth factor-based protocol ^50–52^. Both genotypes generated cells with comparable microglial morphology and expression of the microglial markers IBA1 and TMEM119 (**Figure 1B**). Flow cytometry further demonstrated both efficient HPC and microglial differentiation, with >95% of cells expressing CD43, CD34, CD11b, and CD45 in both genotypes (**Supplemental Figure 2A-B**). Thus, *APOE3*Ch did not overtly alter microglial differentiation or identity.

**Figure 1.**
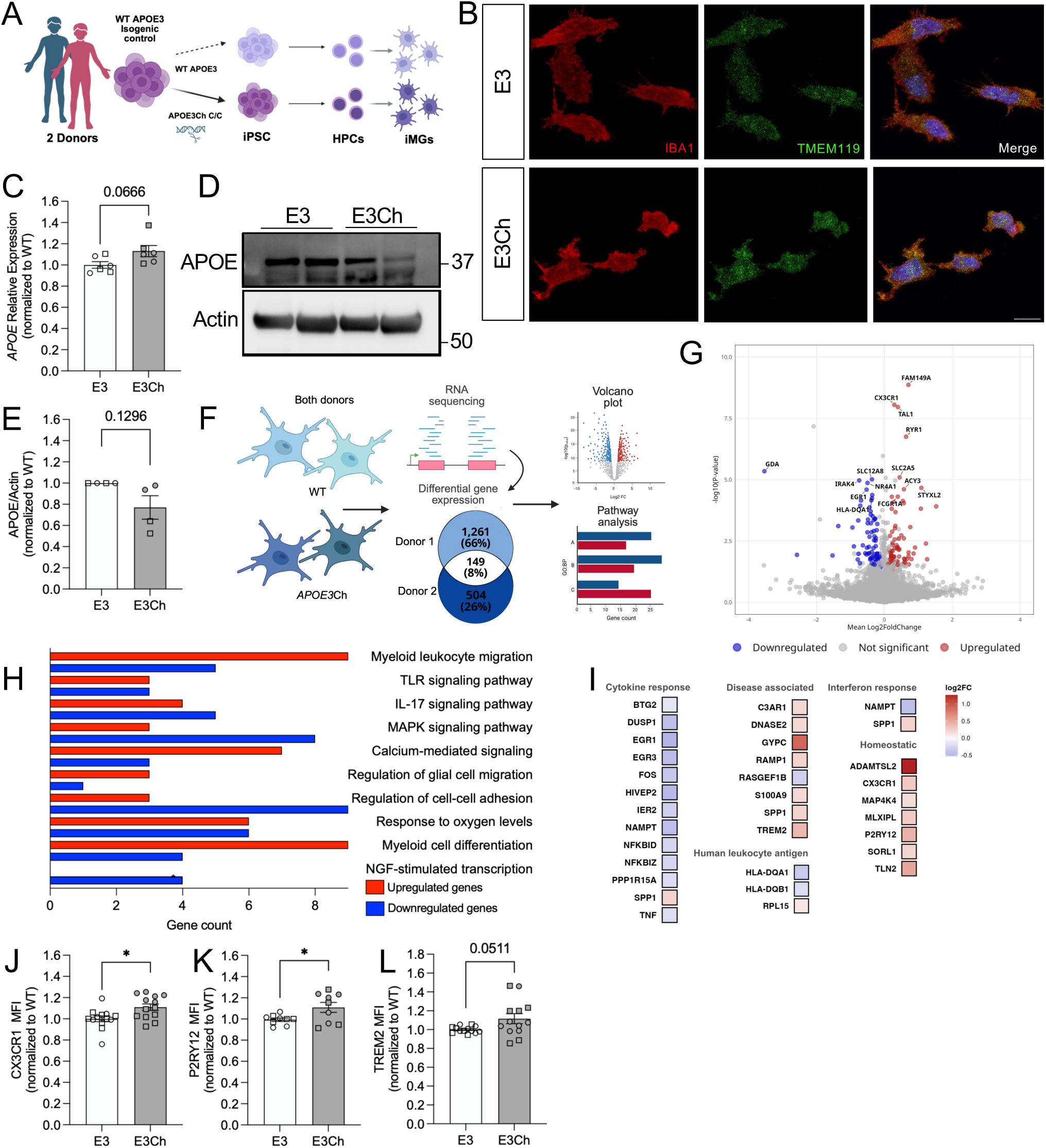
*APOE3* Christchurch shifts human microglia toward a distinct transcriptional state. A. Workflow for microglia differentiation. B. Immunocytochemistry of iMGs for IBA1 and TMEM119. Scale bar 10µM. C. APOE expression across donors. Expression values represent DESeq2 size factor, normalized counts extracted separately for each donor and normalized relative to *APOE3* control. n=6. Unpaired two-tailed t-test; p= 0.0666. D. Representative immmunoblot for APOE and Actin. E. Quantification of APOE, normalized to Actin, relative to *APOE3* controls. n= 4 differentiations. Unpaired two-tailed t-test; p= 0.1296. F. RNAseq workflow. G. Volcano plot. Blue significantly downregulated genes (FDR p<0.05; Loc2FC>0). Red, significantly up-regulated (FDR p<0.05; Loc2FC>0). Grey, not significant. H. Pathway analysis of differentially expressed genes (FDR p<0.05). Blue bars, down-regulated genes. Red bars, up-regulated genes. I. Heatmap of microglial states genes differential expression in *APOE3*Ch compared to *APOE3* control. J-L. Homeostatic markers measured by flow cytometry. CX3CR1, P2RY12, and TREM2 MFI quantified. n=9-13. Unpaired two-tailed t-test; *p≤0.05, ns=0.0511. Data are from two independent donors. Circles, donor 1; squares, donor 2.

Because *APOE* sequence variants can influence *APOE* expression and protein handling ^53,54^, we next examined whether the Christchurch substitution altered APOE transcript and protein abundance in iMGs. *APOE* transcript levels were modestly increased in *APOE*3Ch microglia, although this difference did not reach statistical significance (**Figure 1C**; p=0.06). In contrast, intracellular APOE protein levels were unchanged between *APOE3* and *APOE3*Ch by immunoblotting (**Figure 1D-E**). These findings indicate that *APOE3*Ch-associated phenotypes occur without a detectable change in steady-state intracellular APOE protein abundance.

Microglia adopt dynamic functional states that are defined in large part by distinct transcriptional programs that change in response to the surrounding environment and disease associated stress ^55,56^. To determine whether *APOE3Ch* alters microglial states, we performed transcriptomic profiling of *APOE3* and isogenic *APOE3*Ch iMGs (**Figure 1F**). Principal component analysis clustered samples primarily by donor rather than genotype (**Supplemental Figure 2C**), indicating that *APOE3*Ch does not broadly disrupt microglial identity. Nevertheless, differential expression analysis identified a distinct *APOE3*Ch-associated transcriptional signature (**Figure 1G; Supplemental Table 2-4**). Pathway analysis of significantly differentially expressed genes revealed changes in pathways related to immune-cell migration and chemotaxis, immune signaling, signal transduction, and cellular stress responses (**Figure 1H**). To place these transcriptional changes within defined microglial states, we examined gene signatures described by Mancuso et al ^57^. *APOE3*Ch microglia showed increased expression of genes associated with homeostatic microglia, including *CX3CR1, P2RY12,* and *SORL1*, together with increased expression of selected activation-associated genes, including *SPP1* and *TREM2*, and downregulation of genes associated with cytokine-responsive microglia (*EGR1, FOS*, and *TNF*) (**Figure 1I; Supplemental Table 4**). These findings suggest that *APOE3*Ch does not simply maintain microglia in a canonical homeostatic state but instead promotes a transcriptional program that combines homeostatic features with selected activation-associated responses.

We next assessed whether key features of this transcriptional state were reflected at the protein level. Flow cytometry demonstrated significantly increased surface expression of CX3CR1 and P2RY12 in *APOE3*Ch microglia relative to isogenic *APOE3* controls (**Figure 1J-K**). TREM2 was also increased, although this difference did not reach statistical significance (**Figure 1L**; p=0.051), whereas HLA-DR and CLEC7A were unchanged (**Supplemental Figure 3A-B**). These findings identify an *APOE*3Ch-associated microglial state that is characterized by enhanced expression of homeostatic and sensing programs together with selective activation-associated programs.

### APOE3 Christchurch enhances microglial processing of myelin and tau

Efficient uptake and intracellular processing of extracellular material are central functions of microglia ^58–61^. To determine whether *APOE3*Ch alters microglial cargo handling, we first examined uptake of fluorescently labeled oligomeric amyloid-β (Aβ1–42) by flow cytometry. Aβ uptake was similar between *APOE3* and *APOE3*Ch microglia (**Supplemental Figure 3C-D**), indicating that *APOE3*Ch does not broadly increase the internalization of extracellular substrates. We next examined the processing of myelin, a lipid-rich substrate routinely cleared by microglia. Human myelin was conjugated to pHrodo, a pH-sensitive fluorophore that increases in fluorescence as labeled cargo is delivered to acidic endosomal and lysosomal compartments (**Figure 2A**). Live-cell imaging demonstrated increased myelin-pHrodo signal over time in *APOE3*Ch microglia compared with isogenic *APOE3* controls (**Figure 2B**). Quantification of the area under the curve (AUC) across the imaging period confirmed a significant increase in myelin-pHrodo signal in *APOE3*Ch microglia (**Figure 2C**). Thus, *APOE3*Ch enhances the uptake and/or trafficking of myelin to acidic degradative compartments.

**Figure 2.**
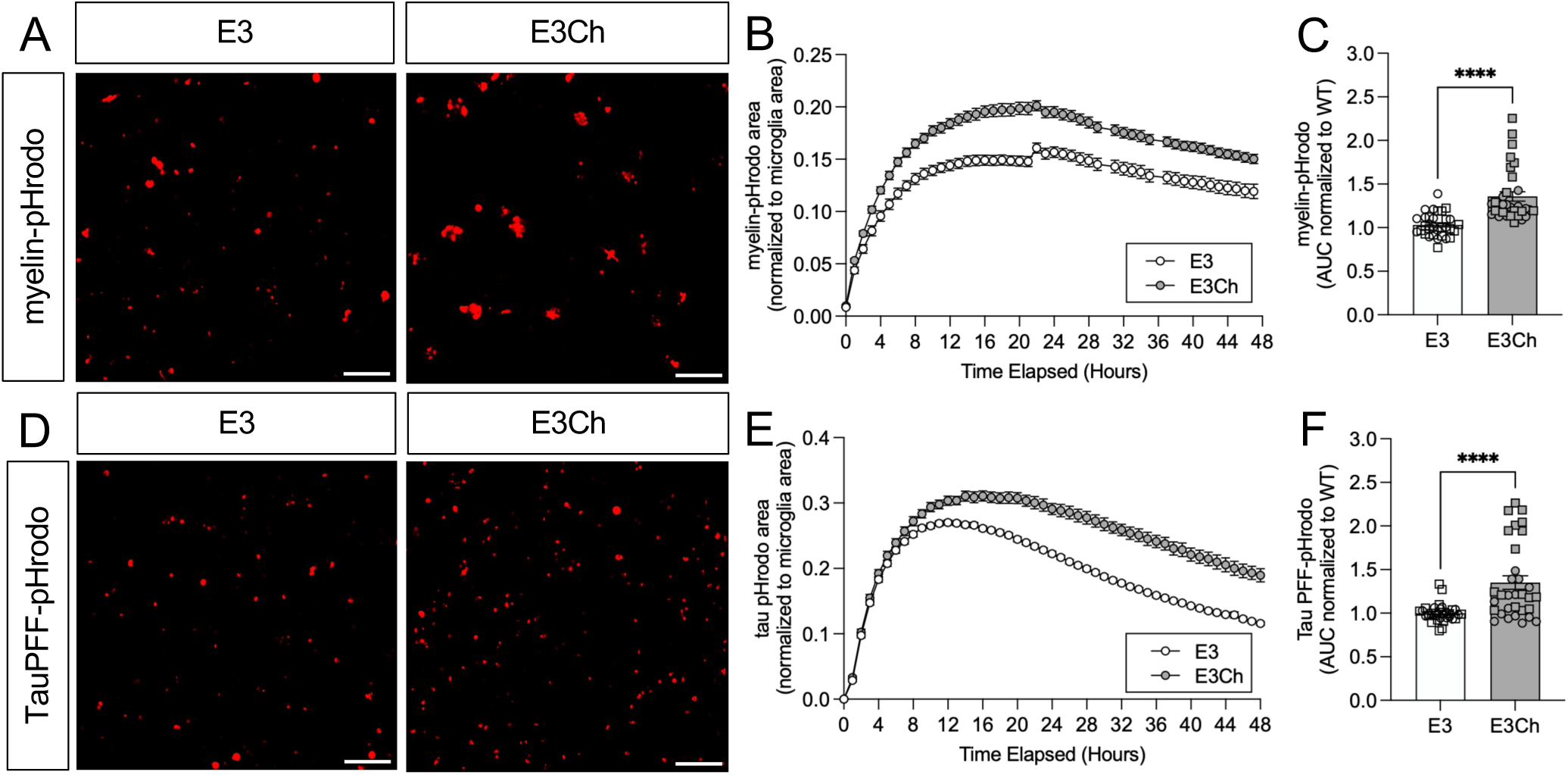
*APOE3* Christchurch enhances microglial processing of myelin and tau. iMG were treated with human myelin-pHrodo (20µg/mL) or taupFF-pHrodo (250µM) and analyzed by Incucyte live imaging over 48hrs. A. Representative images of *APOE3* and *APOE3*Ch iMG treated with hMyelin-pHrodo at 48h time point. B. Quantification of hMyelin-pHrodo fluorescent area normalized to cell area over time form a representative differentiation. n=8. C. Quantification of hMyelin-pHrodo at 48hrs. Data from two independent differentiation across two donors were normalized to *APOE3* within each differentiation. n=32. D. Representative images of *APOE3* and *APOE3*Ch iMG treated with tauPFF-pHrodo at 48h time point. E. Quantification of taupFF-pHrodo fluorescent area normalized to cell area over time form a representative differentiation. n=8. F. Quantification of taupFF-pHrodo at 48hrs. Data are from two independent differentiation across two donors were normalized to *APOE3* within each differentiation. Circles, donor 1; squares, donor 2. n=32. Two-tailed unpaired t-test with Welch’s correction; ****p≤0.0001.

We then asked whether this phenotype extended to aggregated tau, a disease-relevant substrate. Tau preformed fibrils conjugated to pHrodo (tau PFF-pHrodo) similarly showed increased accumulation in acidic compartments in *APOE3*Ch microglia over time (**Figure 2D-E**). AUC analysis confirmed significantly greater tau PFF-pHrodo signal in *APOE3*Ch microglia compared with *APOE3* controls (**Figure 2F**). To determine whether enhanced myelin and tau processing was associated with increased expression of receptors involved in cargo recognition and uptake, we measured AXL, MERTK, and LRP1 by flow cytometry. MERTK and LRP1 expression were unchanged, whereas AXL was significantly reduced in *APOE3*Ch microglia (**Supplemental Figure 3E-G**). Together, these findings demonstrate that *APOE3*Ch selectively enhances microglial processing of myelin and aggregated tau without a generalized increase in Aβ uptake or increased abundance of these selected uptake-associated receptors.

### APOE3 Christchurch remodels the LAMP1-positive lysosomal compartment

Given the increased delivery of myelin and tau to acidic compartments in *APOE3*Ch microglia, we asked whether this phenotype was accompanied by changes in the lysosomal compartment. We examined LAMP1-positive structures by immunocytochemistry and used three-dimensional image analysis to quantify lysosomal morphology and spatial organization (**Figure 3A-B**). *APOE3*Ch microglia exhibited a significant reduction in mean LAMP1-positive vesicle volume (**Figure 3C**) and fewer LAMP1-positive vesicles per cell compared with *APOE3* controls (**Figure 3D**). In addition, the distance between the nucleus and the most peripheral LAMP1-positive vesicle was significantly reduced in *APOE3*Ch microglia (**Figure 3E**), consistent with a more spatially restricted, perinuclear distribution of the LAMP1-positive compartment. To determine whether these imaging changes were accompanied by altered LAMP1 abundance, we measured LAMP1 protein by immunoblotting (**Figure 3F**). LAMP1 protein levels were significantly reduced in *APOE3*Ch microglia relative to *APOE3* controls (**Figure 3G**), consistent with the reduction in LAMP1-positive structures observed by imaging. Together, these findings demonstrate that *APOE3*Ch remodels the microglial LAMP1-positive lysosomal compartment, with reduced LAMP1 abundance, fewer and smaller LAMP1-positive structures, and a more perinuclear distribution. These structural changes prompted us to determine whether lysosomal function was similarly altered in *APOE3Ch* microglia.

**Figure 3.**
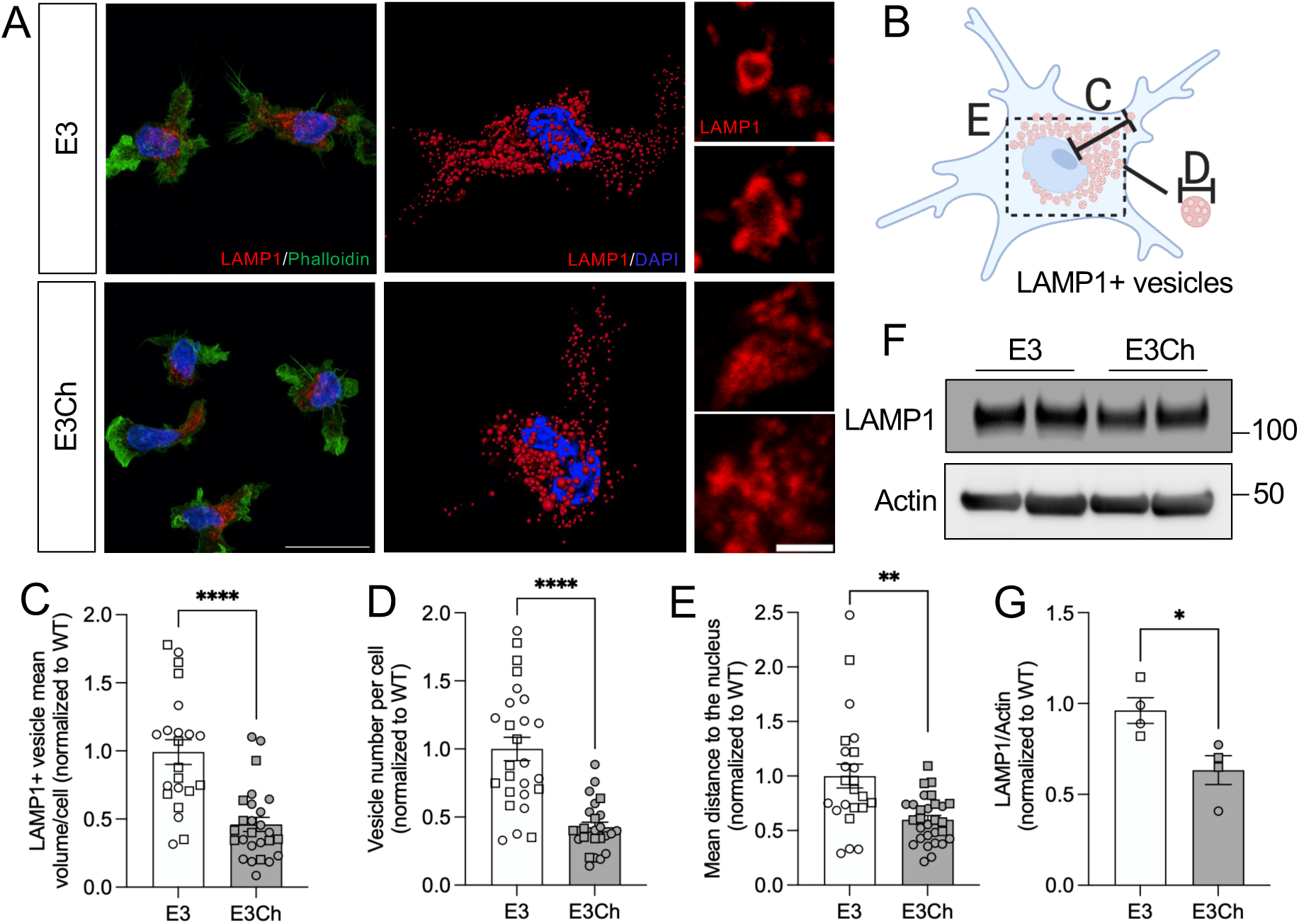
*APOE3* Christchurch remodels the LAMP1-positive lysosomal compartment. A. Immunocytochemistry for LAMP1-positive vesicles. Representative images from a Nikon AXR NSPARC confocal, acquired at 60x, with 4.6x zoom. Scale bar is 25µM. Inset scale bar, 2µM. LAMP1 (red), phalloidin (green), nuclei (blue). B. Diagram of quantification of LAMP1-positive vesicles represented in C-E. All quantification was performed in Phalloidin or IBA1 positive cells. C. Quantification of LAMP1-positive vesicle volume. D. Quantification of number of LAMP1-positive vesicles. E. Quantification of LAMP1-positive vesicles distance to nuclear membrane. F. Representative immunoblots for LAMP1 and actin showing four independent differentiations. G. Quantification of LAMP1 levels normalized to actin, expressed relative to *APOE3* controls. n=4. Two-tailed unpaired t-test; *p≤0.05, ** p≤0.01, **** p≤0.0001. Data are from two independent donors. Circles, donor 1; squares, donor 2.

### APOE3 Christchurch enhances lysosomal proteolytic capacity

The remodeling of the LAMP1-positive compartment in *APOE3*Ch microglia prompted us to determine whether lysosomal function was also altered. We first assessed overall proteolytic activity using DQ-BSA, a self-quenched substrate that becomes fluorescent following proteolytic cleavage after delivery to degradative compartments (**Figure 4A**). Live-cell imaging demonstrated increased DQ-BSA fluorescence over the 24-hour imaging period in *APOE*3Ch microglia compared with *APOE3* controls (**Figure 4B**). Quantification of the AUC across the imaging period confirmed significantly increased DQ-BSA signal in *APOE3*Ch microglia (**Figure 4C**), indicating enhanced proteolytic processing.

**Figure 4.**
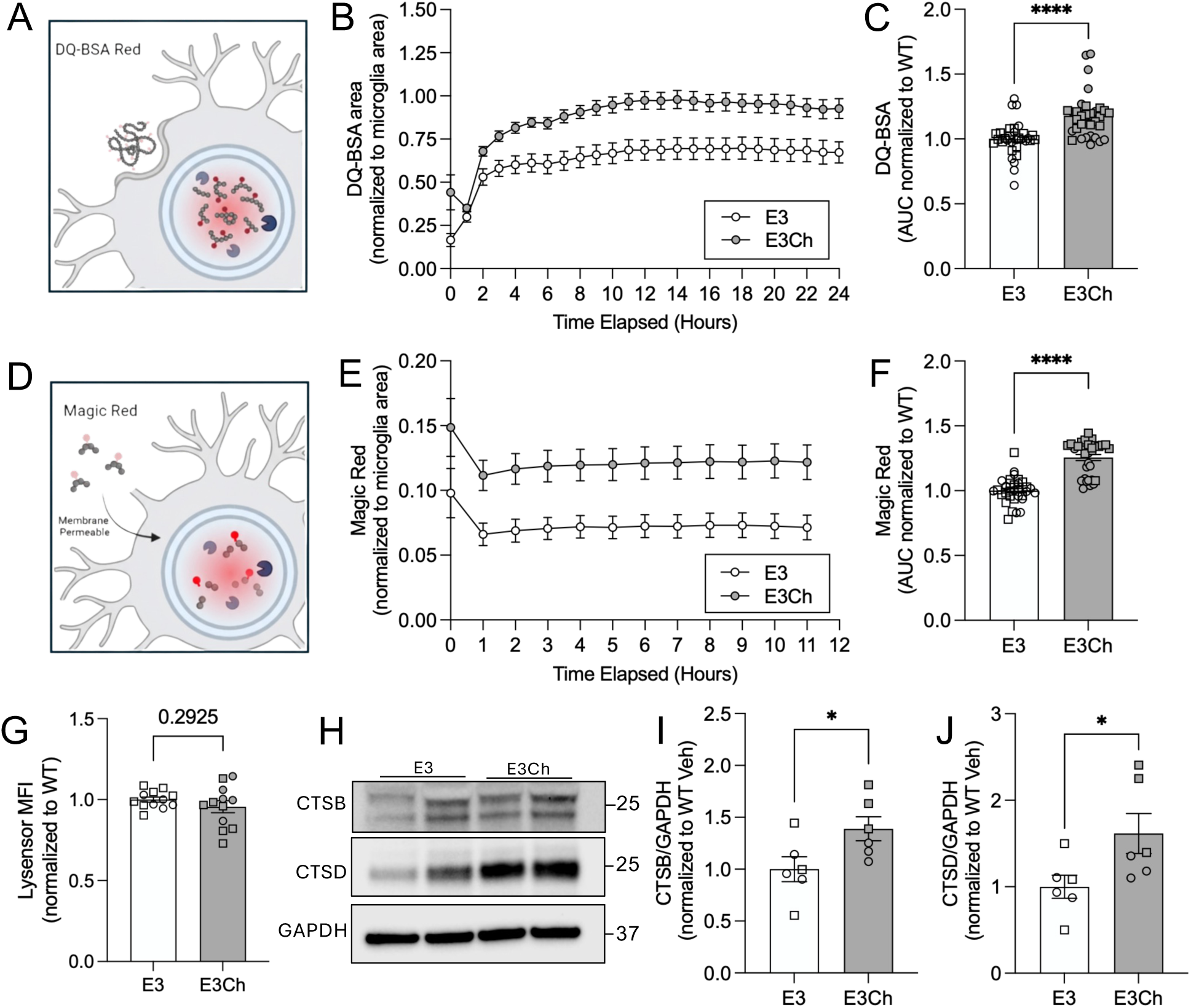
*APOE3* Christchurch enhances lysosomal proteolytic capacity. To measure lysosomal proteolysis, iMGs were treated with DQ-BSA (1µg/mL) and analyzed by Incucyte live imaging over 24 hrs. A. Diagram of DQ-BSA mechanism of action. B. Quantification of DQ-BSA total fluorescent area normalized to cell area over time from a representative differentiation. n=8 wells per genotype. C. Quantification of DQ-BSA area at 24 hours post-treatment. Data from two independent differentiation across two donors. n=32. Two-tailed unpaired t-test with Welch’s correction; ****p≤0.0001. D. Diagram of Magic Red mechanism of action. E. Quantification of Magic Red total fluorescent area normalized to cell area over time from a representative differentiation. n=8 wells per genotype F. Quantification of Magic Red area at 24 hours post-treatment. Data from two independent differentiation across two donors. n=32. Two-tailed unpaired t-test with Welch’s correction; ****p≤0.0001. G. iMGs were treated with LysoSensor and analyzed by flow cytometry. Quantification of LysoSensor geometric mean fluorescent intensity (MFI). n=12. Two-tailed unpaired t-test; ns= 0.2925. H. Representative immunoblot for cathepsin B, cathepsin D, and GAPDH showing three independent differentiations. I. Quantification of cathepsin B protein levels normalized to GADPH, expressed relative to *APOE3* controls. CTSB, n=6. Two-tailed unpaired t-test; *p≤0.05. J. Quantification of cathepsin D protein levels normalized to GADPH, expressed relative to *APOE3* controls. CTSD, n=6. Two-tailed unpaired t-test; *p≤0.05. Data are from two independent donors. Circles, donor 1; squares, donor 2.

Because DQ-BSA signal can be influenced by both substrate delivery and degradation, we next measured cathepsin B activity using Magic Red, a membrane-permeable fluorogenic cathepsin B substrate (**Figure 4D**). *APOE3*Ch microglia exhibited increased Magic Red fluorescence over time compared with *APOE3* controls (**Figure 4E**). AUC analysis across the imaging period confirmed significantly increased Magic Red signal in APOE3Ch microglia (**Figure 4F**), supporting increased cathepsin B activity. Together, these complementary assays indicate that *APOE3*Ch microglia have enhanced lysosomal proteolytic capacity that is not explained solely by increased delivery of extracellular substrates to degradative compartments.

We then asked whether increased proteolytic activity was associated with altered lysosomal acidification. LysoSensor labeling was assessed by flow cytometry. LysoSensor fluorescence intensity was similar between *APOE3* and *APOE3*Ch microglia (**Figure 4G**). This finding suggests that the increased proteolytic activity in *APOE3*Ch microglia occurs without a detectable change in lysosomal acidification. Finally, we examined whether increased lysosomal activity was accompanied by changes in lysosomal protease abundance. Immunoblotting demonstrated significantly increased levels of the mature forms of cathepsin B (CTSB) and cathepsin D (CTSD) in *APOE3*Ch microglia compared with *APOE3* controls (**Figure 4H-J**). Together, these findings demonstrate that *APOE3*Ch enhances lysosomal degradative capacity through increased proteolytic activity and accumulation of mature lysosomal proteases, despite a reduced LAMP1-positive compartment and without a detectable increase in lysosomal acidification.

### APOE3 Christchurch alters autophagy-associated lysosomal convergence

Given the enhanced lysosomal degradative capacity in *APOE3*Ch microglia, we next asked whether the autophagy-lysosome pathway was also altered. Because microglia are difficult to efficiently transfect or transduce with reporter constructs, we assessed the spatial association of autophagic and lysosomal compartments by immunocytochemistry. LAMP1 was used as a marker of the lysosomal membrane, whereas LC3B was used to identify autophagic vesicles and autophagosome-associated membranes (**Figure 5A-B**). We then quantified colocalization between LC3B-positive and LAMP1-positive structures as a measure of convergence between the autophagic and lysosomal compartments. Microglia were treated with rapamycin to stimulate autophagy together with bafilomycin A1 to inhibit lysosomal degradation and promote accumulation of autophagic intermediates, or with vehicle control. Rapamycin and bafilomycin treatment increased LC3B-LAMP1 colocalization in both *APOE3* and *APOE3*Ch microglia compared with their respective vehicle-treated controls (**Figure 5C**). Under basal conditions, *APOE3*Ch and *APO*E*3* microglia showed a similar degree of LC3B-LAMP1 colocalization (**Figure 5C**, p=0.14). Following rapamycin and bafilomycin treatment, however, LC3B-LAMP1 colocalization was significantly greater in *APOE3*Ch microglia than in *APOE3* controls (**Figure 5C**). Thus, increased convergence of LC3B-positive autophagic structures with the LAMP1-positive lysosomal compartment occurs in *APOE3*Ch microglia under conditions that increase autophagic demand.

**Figure 5.**
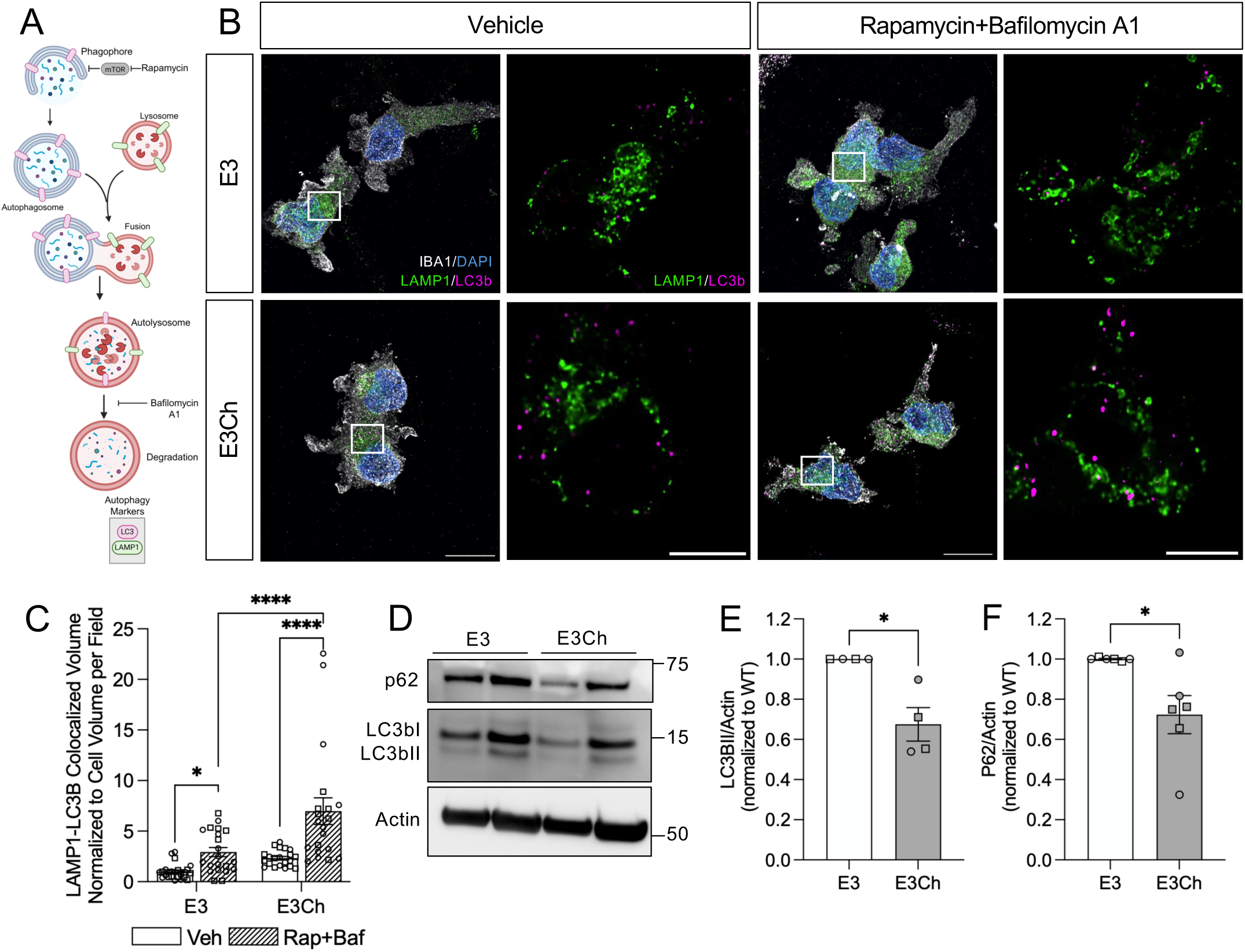
*APOE3* Christchurch alters autophagy-associated lysosomal convergence. A. Autophagy schematic and small molecule interventions. B. Immunocytochemistry for LC3B and LAMP1 upon vehicle or treatment with Rapamycin (1µM, 4h) and Bafilomycin A1 (400nM, 4h). C. Colocalization of LC3B-LAMP1 volume normalized to cell volume per field. (n=21-28; 2 donors) Two-way ANOVA; *p≤0.05, ****p≤0.00001. D. Representative immunoblot for p62, LC3B, and actin. E. Quantification of LC3B-II normalized to actin, expressed relative to *APOE3* controls (n=4). F. Quantification of p62 normalized to actin, expressed relative to *APOE3* controls. (n=6). Two-tailed unpaired t-test with Welch’s correction; *p≤0.05. Data are from two independent donors. Circles, donor 1; squares, donor 2.

To determine whether these changes were accompanied by differences in autophagy-associated proteins at baseline, we measured LC3B-II and p62/SQSTM1 by immunoblotting (**Figure 5D**). LC3B-II is the lipidated form of LC3B associated with autophagic membranes, whereas p62 functions as a selective autophagy cargo receptor that links ubiquitinated cargo to the autophagic machinery and is itself degraded during autophagic processing. *APOE3*Ch microglia exhibited significantly lower levels of both LC3B-II (**Figure 5E**) and p62 (**Figure 5F**) compared with *APOE3* controls. Reduced LC3B-II and p62 abundance is consistent with altered autophagy-lysosome homeostasis. Together, these findings demonstrate that *APOE3*Ch alters the autophagy-lysosome pathway, with greater LC3B-LAMP1 convergence following autophagic stimulation and reduced basal abundance of LC3B-II and p62. In the context of the increased lysosomal proteolytic capacity observed in *APOE3*Ch microglia, these data support coordinated remodeling of lysosomal and autophagy-associated processes.

### APOE3 Christchurch reduces lipid droplet accumulation in microglia

Because lysosomal degradation and autophagy are central to the turnover of intracellular lipid stores, we next asked whether the enhanced degradative phenotype in *APOE3*Ch microglia altered lipid droplet accumulation. Lipid droplets are a major reservoir of neutral lipids in microglia and are closely linked to *APOE*-dependent lipid trafficking and cellular responses to lipid stress ^62,63^. We therefore examined neutral lipid storage at baseline and following lipid loading with oleic acid (OA). Lipid droplets were visualized using BODIPY 493/503 together with Iba1 to identify microglia (**Figure 6A**). BODIPY-positive structures showed extensive colocalization with PLIN2, a lipid droplet-associated protein, confirming their identity as lipid droplets (**Supplemental Figure 4**).

**Figure 6.**
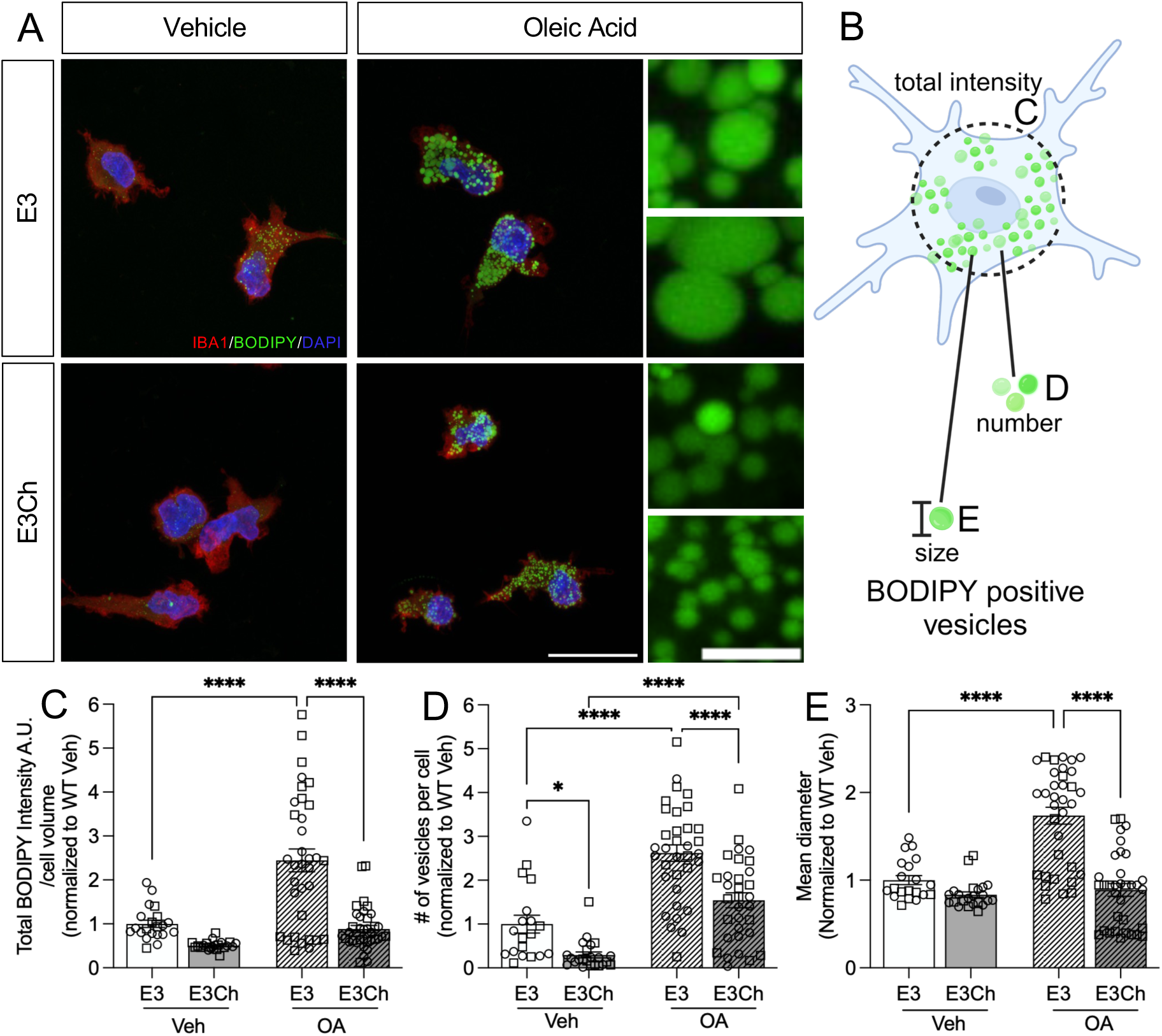
*APOE3* Christchurch reduces lipid droplet accumulation in microglia. A. Immunocytochemistry for neutral lipid droplets using BODIPY after lipid loading by oleic acid treatment. B. Diagram of quantification of BODIPY positive vesicles represented in C-E. All quantification was done on IBA-1 positive cells. C. Quantification of total BODIPY intensity normalized to *APOE3* controls. Brown-Forsythe ANOVA; ****p≤0.0001. D. Quantification of number of BODIPY-positive vesicles per cell normalized to *APOE3* control. Brown-Forsythe ANOVA; ****p≤0.0001. E. Quantification of mean diameter of BODIPY positive vesicles. Two-way ANOVA; ****p≤0.0001. Data are from two independent donors. Circles, donor 1; squares, donor 2.

To quantify the lipid droplet phenotype, we measured total BODIPY intensity normalized to cell volume, lipid droplet number, and mean droplet diameter (**Figure 6B**). At baseline, *APOE3*Ch microglia showed a modest reduction in BODIPY intensity compared with *APOE3* controls that did not reach statistical significance (p=0.066; **Figure 6C**). OA treatment significantly increased BODIPY intensity in *APOE3* microglia, whereas the increase in *APOE3*Ch microglia was more modest and not statistically significant (p=0.110; **Figure 6C**).

Following OA challenge, *APOE3*Ch microglia exhibited significantly lower BODIPY intensity than *APOE3* controls (**Figure 6C**). These findings indicate that *APOE3*Ch microglia exhibit an altered response to lipid loading, with reduced accumulation of neutral lipid under conditions of lipid excess. Lipid droplet number showed a related but distinct pattern. *APOE3*Ch microglia contained significantly fewer BODIPY-positive droplets than *APOE3* controls at baseline (**Figure 6D**). OA treatment significantly increased lipid droplet number in both *APOE3* and *APOE3Ch* microglia (**Figure 6D**), demonstrating that both genotypes retain the capacity to expand lipid droplet stores in response to lipid loading. However, *APOE3*Ch microglia continued to exhibit significantly fewer lipid droplets than *APOE3* controls following OA treatment (**Figure 6D**). Thus, *APOE3*Ch is associated with reduced lipid droplet abundance across basal and lipid-loaded conditions, despite a preserved response to OA. Mean lipid droplet diameter did not differ between genotypes at baseline (p=0.189; **Figure 6E**). OA treatment significantly increased droplet diameter in *APOE3* microglia (**Figure 6E**), whereas droplet size was unchanged in *APOE3*Ch microglia (p=0.630). Consequently, following OA challenge, lipid droplets were significantly smaller in *APOE3*Ch microglia than in *APOE3* controls (**Figure 6E**). Thus, *APOE3*Ch alters both lipid droplet abundance and the response to lipid loading, with the most pronounced differences emerging under conditions of lipid excess. Although lipid-associated pathways were not broadly altered at the transcriptional level, *APOE3*Ch microglia showed differential expression of selected genes involved in lipid metabolism and lysosome-associated trafficking, including *AACS, SORL1,* and *FYCO1* (**Supplemental Table 4**). Together, these findings demonstrate that *APOE3*Ch is associated with altered basal lipid droplet abundance and reduced accumulation and expansion of neutral-lipid stores during lipid challenge, extending the lysosomal and autophagy-associated phenotypes to altered lipid handling.

### Connectivity mapping identifies compounds that recapitulate selected APOE3 Christchurch functional phenotypes

Having defined a distinct *APOE3*Ch-associated transcriptional and functional state in human microglia, we next asked whether components of this phenotype could be pharmacologically reproduced in *APOE3* microglia. We used the *APOE3*Ch transcriptional signature (**Supplemental Table 4**) to perform Connectivity Map (CMap) analysis and identify perturbations predicted either to mimic or oppose the direction of gene-expression changes associated with *APOE3*Ch (**Figure 7A**). Positive connectivity scores identified perturbations predicted to reproduce the *APOE3*Ch-associated signature, whereas negative scores identified perturbations predicted to reverse it. To increase biological relevance to microglia, we focused on perturbational signatures generated in the myeloid cell lines THP-1 and U937. This analysis identified 847 compounds predicted to mimic and 1,125 compounds predicted to reverse the *APOE3*Ch transcriptional signature (**Supplemental Table 5**). Mimic compounds were enriched for several pharmacologic classes, including PI3K inhibitors, adrenergic receptor agonists, and phosphodiesterase inhibitors, whereas compounds predicted to reverse the signature included topoisomerase, DNA synthesis, and tubulin inhibitors (**Figure 7A**). We next identified the highest-ranking mimic and reversal compounds shared across the *APOE*3Ch signatures and ranked them according to normalized connectivity score (**Figure 7B**).

**Figure 7.**
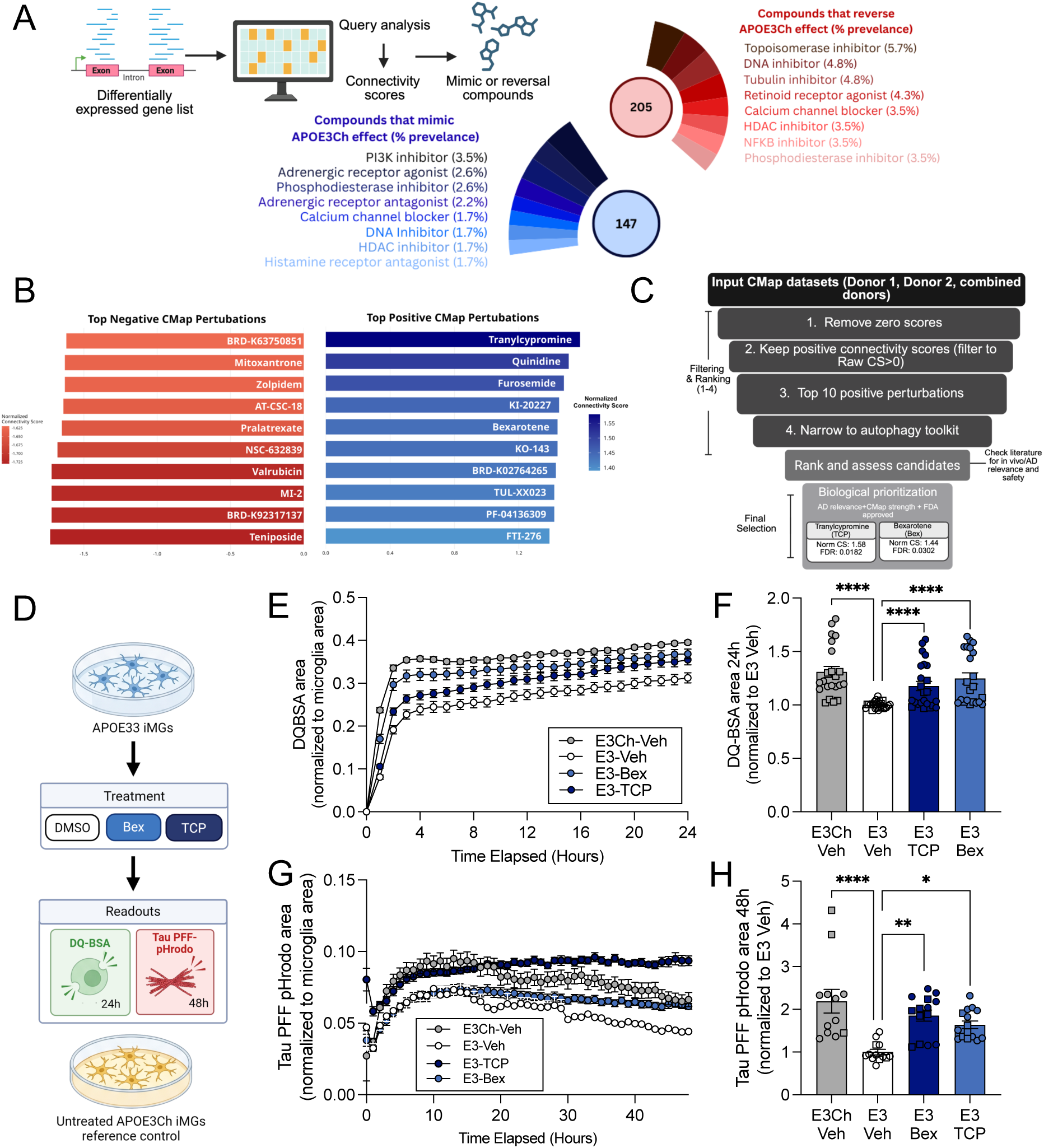
Connectivity mapping identifies compounds that recapitulate selected APOE3 Christchurch functional phenotypes. A. Schematic of connectivity map analysis from iMGs. and fan chart representing mechanism of action of mimic and reversal compounds of *APOE3*Ch iMGs. Blue, *APOE3Ch* mimic. Red, *APOE3Ch* reversal. B. Top ten reversal and mimic compounds indicated by highest connectivity score. C. Diagram indicating compound selection. D. Schematic of drug treatments. E. Quantification of DQ-BSA total fluorescent area normalized to cell area over time from a representative differentiation. n=22-24 wells per group F. Quantification of DQ-BSA area expressed relative to *APOE3* vehicle at 24 hours post-treatment. Two-way ANOVA; ****p≤0.0001. G. Quantification of taupFF-pHrodo total fluorescent area normalized to cell area over time from a representative differentiation. n=6-12 wells per group. H. Quantification of taupFF-pHrodo total fluorescent area normalized to cell area and expressed relative to *APOE3* vehicle at 48 hours post-treatment. Two-way ANOVA; *p≤0.05, ***p≤0.001. Data are from two independent donors. Circles, donor 1; squares, donor 2.

Because our functional studies identified enhanced lysosomal proteolysis and cargo processing as prominent features of *APOE3*Ch microglia, we prioritized predicted mimics with established links to proteostasis, lysosomal function, or related degradative pathways and with pharmacologic properties suitable for experimental testing (**Figure 7C**). This approach identified two FDA-approved compounds for further study: tranylcypromine (TCP), a monoamine oxidase inhibitor with additional activity toward LSD1/KDM1A, and bexarotene (Bex), a retinoid X receptor agonist with established effects on *APOE*- and lipid-associated pathways. These compounds act through distinct mechanisms but were both predicted to reproduce components of the *APOE3*Ch-associated transcriptional state. We next asked whether TCP or Bex could reproduce the enhanced degradative phenotype observed in *APOE3*Ch microglia. *APOE3* microglia were treated with each compound, and lysosomal proteolytic activity was assessed using DQ-BSA (**Figure 7D**). Both TCP and Bex significantly increased DQ-BSA signal relative to vehicle-treated *APOE3* microglia (**Figure 7E-F**), shifting proteolytic activity toward the level observed in *APOE3*Ch microglia. To determine whether these compounds also altered processing of a disease-relevant substrate, tau PFF-pHrodo was used to monitor uptake and delivery of aggregated tau to acidic endosomal and lysosomal compartments. Both TCP and Bex significantly increased tau PFF-pHrodo signal in *APOE3* microglia compared with vehicle-treated controls (**Figure 7G-H**). Bex and TCP increased tau processing to levels comparable to *APOE3*Ch microglia (**Figure 7G-H**). Together, these findings demonstrate that transcriptional features associated with the protective *APOE3*Ch variant can be used to identify compounds that reproduce selected functional components of the *APOE3*Ch microglial phenotype. Two independently prioritized compounds enhanced lysosomal proteolysis and tau processing in *APOE3* microglia, providing proof of principle that protective genetic states can be leveraged to identify pharmacologically inducible pathways relevant to AD.

## Discussion

This study defines cell-autonomous effects of *APOE* Christchurch in human microglia that extends from transcriptional state to coordinated changes in cargo handling, lysosomal organization, degradative function, autophagy-associated processes, and lipid storage. A central feature of the *APOE3*Ch phenotype is the dissociation between the size of the LAMP1-positive compartment and its degradative performance. Although *APOE3*Ch microglia exhibited reduced LAMP1 abundance and a smaller, more perinuclear LAMP1-positive compartment without a detectable change in lysosomal acidification, they showed greater proteolytic activity and increased abundance of mature lysosomal cathepsins. This enhanced degradative competence was accompanied by greater processing of myelin and aggregated tau, altered basal lipid droplet abundance, and reduced neutral-lipid accumulation during lipid challenge. Together, these findings suggest that *APOE3*Ch alters the efficiency and organization of microglial degradative pathways rather than simply expanding the lysosomal compartment. Moreover, compounds nominated from the *APOE3*Ch transcriptional signature reproduced selected functional features of this state in *APOE3* microglia, providing proof of principle that protective *APOE* biology can be deconstructed into therapeutically actionable cellular targets.

*APOE* has long been recognized as the strongest common genetic determinant of late-onset AD risk, but the identification of rare protective *APOE* variants has provided an opportunity to define biological mechanisms that promote resilience rather than disease susceptibility ^4,5^. The *APOE3*Ch homozygous carrier was particularly informative because cognitive impairment was delayed by decades despite extensive cerebral amyloid pathology, with substantially less tau pathology and neurodegeneration than expected ^6^. *APOE3*Ch has reduced interactions with heparan sulfate proteoglycans and lipoprotein receptors, and Christchurch-like disruption of these interactions can reduce *APOE*-associated toxicity and tau-related phenotypes ^6,10^. Additional studies suggest that *APOE3*Ch can influence tau binding and propagation, inflammatory signaling, glial responses, and pathological substrate handling, supporting a model in which protection arises through multiple complementary mechanisms rather than a single effect on amyloid or tau ^11,49,64–66^.

Our findings identify microglial state as one component of this protective biology. *APOE3*Ch did not shift microglia uniformly toward either a canonical homeostatic or disease-associated state. Instead, *APOE3*Ch increased expression of homeostatic and sensing features, including CX3CR1 and P2RY12, together with selected activation-associated features such as TREM2. This mixed phenotype is consistent with the increasing recognition that microglial activation states are heterogeneous and cannot be interpreted along a simple homeostatic-to-dysfunctional axis. Disease-associated microglial programs can include adaptive responses required for containment and processing of pathological material, while chronic or inappropriate engagement of related pathways can contribute to dysfunction ^12,18^. Importantly, the *APOE3*Ch transcriptional and surface-marker changes occurred without a detectable difference in steady-state intracellular APOE protein abundance, suggesting that the variant alters microglial function rather than simply changing the amount of APOE produced.

The functional consequences of this state were evident in the handling of extracellular substrates. *APOE3*Ch microglia showed increased myelin- and tau-PFF-pHrodo signals, indicating greater accumulation of these substrates within acidic endosomal and lysosomal compartments, whereas uptake of fluorescent Aβ was unchanged. This substrate selectivity argues against a generalized increase in phagocytosis. Moreover, the phenotype was not associated with increased abundance of AXL, MERTK, or LRP1, suggesting that enhanced cargo processing cannot be readily explained by increased expression of these uptake-associated receptors. Because pHrodo fluorescence integrates substrate internalization, intracellular trafficking, and delivery to acidic compartments, these experiments do not distinguish which step is primarily altered. This distinction is particularly important in the context of *APOE3*Ch, where protection may involve both reduced extracellular propagation of tau and more efficient degradation of material that is internalized. *APOE3*Ch has been associated with reduced tau propagation in some cellular and *in vivo* models, whereas in other contexts *APOE3*Ch increases tau uptake together with enhanced degradation and reduced release ^11,49,65^. These findings suggest that the protective effect of *APOE3Ch* may depend not simply on how much tau is internalized, but on how efficiently internalized tau is processed and whether it is subsequently degraded or released.

The lysosomal phenotype provides a potential mechanism linking these observations. Despite greater delivery of myelin and tau to acidic compartments, *APOE3*Ch microglia did not show expansion of the LAMP1-positive compartment. Instead, LAMP1 protein abundance, LAMP1-positive vesicle number, and LAMP1-positive vesicle volume were reduced, and the compartment was distributed closer to the nucleus. Because LAMP1 itself is decreased, these findings should not be interpreted as definitive evidence that *APOE3*Ch microglia contain fewer lysosomes. Rather, they indicate substantial remodeling of the LAMP1-positive compartment. This distinction is important because lysosomal abundance and lysosomal performance are not equivalent. Lysosomal expansion can accompany impaired degradation and accumulation of incompletely processed substrates, while altered delivery of APOE-associated lipid cargo to lysosomes can itself influence lysosomal stress and toxicity ^35,44^.

In contrast to the reduced LAMP1-associated measures, *APOE3*Ch microglia exhibited greater lysosomal degradative activity. DQ-BSA processing and cathepsin B activity were increased, and the mature forms of both CTSB and CTSD were more abundant. These findings provide complementary functional and biochemical evidence that the *APOE3*Ch lysosomal compartment has greater proteolytic competence. LysoSensor measurements were unchanged, arguing against increased acidification as the primary explanation for this phenotype. Acidification is an important determinant of lysosomal proteolysis and can limit microglial degradation of amyloid when insufficient, but our results indicate that *APOE3*Ch enhances degradative performance without a detectable shift in this parameter ^37^. Increased abundance of mature lysosomal proteases provides a more direct potential explanation for the enhanced degradative phenotype. Together, these observations support a model in which *APOE3*Ch enhances lysosomal quality and degradative competence rather than lysosomal quantity or acidity.

This interpretation is also relevant to the relationship between lysosomal function and microglial state. Chronic disruption of lysosomal function can itself drive transcriptional and epigenetic programs that resemble disease-associated microglial states, suggesting that lysosomal dysfunction is not merely a consequence of microglial activation but can actively shape cellular identity ^35,47^. Our findings suggest a potentially protective counterpart to this relationship. *APOE3*Ch microglia retain selected activation-associated features while simultaneously exhibiting increased lysosomal proteolytic capacity, raising the possibility that effective processing of pathological cargo allows microglia to engage adaptive responses without transitioning toward poorly degradative states. This framework may help explain why conventional transcriptional categories alone are insufficient to define whether a microglial state is protective or detrimental.

Changes in autophagy-associated processes further support remodeling of pathways that deliver substrates to lysosomes. *APOE3*Ch microglia showed greater LC3B-LAMP1 colocalization following rapamycin and bafilomycin treatment, together with reduced basal LC3B-II and p62 abundance. LC3-dependent pathways contribute to the processing of both intracellular and extracellular substrates in microglia, including noncanonical LC3-associated mechanisms that facilitate Aβ clearance and restrain inflammatory responses ^28^. In our study, greater LC3B-LAMP1 colocalization under stimulation suggests increased convergence or accumulation of autophagic and lysosomal structures when pathway demand is increased. Reduced p62, a selective autophagy cargo receptor that is itself degraded during autophagic processing, and reduced LC3B-II are also consistent with altered autophagy-lysosome homeostasis. However, static measurements of LC3B-II and p62 and spatial colocalization of LC3B and LAMP1 do not directly measure autophagic flux or membrane fusion. These findings therefore extend the lysosomal phenotype to autophagy-associated processes.

The lipid-droplet phenotype provides an additional functional dimension to this altered degradative state and directly connects the lysosomal findings to APOE biology. Microglia encounter substantial lipid loads derived from myelin, damaged membranes, and phagocytosed cellular material, making coordination between substrate uptake, intracellular lipid trafficking, storage, and degradation particularly important. Chronic phagocytic challenge can result in cholesterol accumulation when downstream lipid-processing pathways are impaired, demonstrating that efficient uptake does not necessarily translate into efficient clearance ^67^. Lipid-droplet accumulation is similarly associated with dysfunctional microglial states in aging and AD, including impaired phagocytosis, oxidative stress, and inflammatory activation ^43^. *APOE4* further promotes lipid-droplet accumulation and altered triglyceride metabolism in human microglia, and manipulation of these lipid pathways can influence microglial inflammatory and functional states ^15,45^.

*APOE3*Ch microglia showed an altered lipid droplet phenotype that became most pronounced during lipid challenge. At baseline, *APOE3*Ch microglia contained fewer lipid droplets than *APOE3* controls, although total BODIPY intensity and mean droplet size were not significantly different. Following oleic acid exposure, lipid droplet number increased in both genotypes, demonstrating that *APOE3*Ch microglia retain the capacity to generate lipid droplets in response to lipid loading. However, total BODIPY intensity increased significantly only in *APOE3* microglia, and oleic acid induced a marked increase in droplet size in *APOE3* but not *APOE3*Ch cells. Consequently, following lipid challenge, *APOE3*Ch microglia contained less neutral lipid, fewer lipid droplets, and smaller droplets than *APOE3* controls. These findings indicate that *APOE3*Ch alters lipid storage and limits the accumulation and expansion of lipid droplets under conditions of lipid excess. This phenotype is consistent with a broader relationship between APOE-dependent lipid trafficking, lysosomal function, and neurodegenerative phenotypes. Reduced delivery of potentially pathogenic APOE-associated lipid cargo to lysosomes can protect against lysosomal stress, while increasing lipid efflux through LXR-ABCA1 pathways reduces glial lipid accumulation and ameliorates tau-associated neurodegeneration ^44,68^. Protective *APOE* variants may additionally facilitate removal of oxidized phospholipids and preserve endolysosomal function under lipid stress ^69^.

Interestingly, the lipid droplet phenotype was not accompanied by broad transcriptional enrichment of lipid-metabolism pathways. Selected genes involved in lipid synthesis, metabolism, and intracellular trafficking were altered, but the magnitude of the cellular response to lipid loading exceeded the lipid-associated transcriptional signal. This disconnect suggests that *APOE3*Ch-dependent lipid handling may be influenced substantially by post-transcriptional processes, including intracellular trafficking, lipid mobilization, efflux, oxidation, or lysosomal turnover. The current experiments do not distinguish among these possibilities, and the reduced accumulation of neutral lipid following lipid challenge should not be interpreted as direct evidence of increased lipophagy. Nevertheless, the convergence of enhanced lysosomal proteolysis, altered autophagy-associated lysosomal convergence, increased processing of lipid-rich myelin, and reduced lipid accumulation during lipid challenge supports a coordinated change in how *APOE3*Ch microglia manage proteostatic and metabolic cargo.

These cell-autonomous microglial effects likely represent one component of a broader *APOE3*Ch protective program operating across brain cell types. *APOE3*Ch has been associated with altered handling of tau and lipid cargo in astrocytes, changes in amyloid pathology *in vivo*, reduced extracellular APOE-receptor interactions, enhanced microglial phagocytic activity against tau, and suppression of inflammatory pathways linked to tau pathology ^10,11,49,64–66^. The direction of individual cellular phenotypes can vary according to cell type and substrate, arguing against a model in which *APOE3*Ch protection is defined simply by increased or decreased uptake, activation, or *APOE* expression. Instead, the variant may alter the fate of pathogenic and lipid cargo after it encounters brain cells, favoring pathways that reduce propagation, improve degradation, or limit cellular stress. In microglia, our findings identify enhanced lysosomal degradative competence as one cell-intrinsic component of this broader protective biology.

This framework is particularly relevant to the unusual dissociation between extensive amyloid deposition and limited tau pathology observed in the original *APOE3*Ch homozygous carrier. Reduced interactions of *APOE3*Ch with HSPG-LRP1 may enhance tau binding and degradation through receptors such as LRP1 ^49^, while enhanced intracellular degradative competence may increase the likelihood that internalized pathological material is effectively processed rather than accumulated or rereleased. Suppression of maladaptive inflammatory signaling may provide an additional layer of protection during exposure to tau pathology ^6,10,11,64^. These mechanisms are not mutually exclusive. Rather, they suggest that *APOE3*Ch resilience may emerge from coordinated effects on extracellular substrate interactions, intracellular trafficking and degradation, lipid homeostasis, and glial responses to pathological stress.

A major goal of studying protective human genetic variants is to determine whether the underlying biology can be engaged therapeutically in individuals who do not carry the protective allele. We therefore used the *APOE3*Ch transcriptional signature to identify compounds predicted to shift *APOE3* microglia toward components of the Christchurch-associated state. Bexarotene and tranylcypromine (TCP) were prioritized based on connectivity to the *APOE3*Ch signature, relevance to proteostatic pathways, and pharmacologic tractability. Bexarotene is an RXR agonist that activates RXR–LXR signaling, increasing expression of *APOE* and *ABCA1* and promoting APOE production and lipidation. In AD models, these effects have been associated with enhanced Aβ clearance, improved lipid handling, and reduced glial lipid accumulation, and LXR/RXR pathway activation has also been shown to ameliorate tau-associated lipid dysregulation and neurodegeneration ^70–72^. TCP is an irreversible monoamine oxidase inhibitor that can also inhibit the histone demethylase LSD1/KDM1A, providing a potential route to transcriptional regulation of proteostatic pathways, including mTOR–TFEB-associated lysosomal and autophagic programs ^73,74^. Although TCP has been less extensively studied in AD than bexarotene, preclinical studies suggest that it can suppress neuroinflammatory signaling and reduce microglial activation, processes implicated in AD pathogenesis ^75^. Despite these distinct mechanisms, both compounds increased DQ-BSA processing and tau-PFF-pHrodo signal in *APOE3* microglia, indicating that selected functional features of the *APOE3Ch* phenotype can be induced pharmacologically. These experiments do not establish complete transcriptional or functional phenocopy of *APOE3*Ch, but they provide proof of principle that protective genetic states can be leveraged to identify pharmacologically accessible pathways capable of modifying disease-relevant microglial functions.

More broadly, these findings illustrate the value of protective human genetic variants for identifying cellular programs that may be therapeutically leveraged in AD. *APOE3*Ch appears to not only alter the abundance of pathological substrates or degradative organelles, but also the efficiency with which microglia traffic, process, and dispose of protein and lipid cargo. In microglia, this state is characterized by increased lysosomal degradative competence, altered autophagy-associated lysosomal convergence, and a reduced propensity to accumulate and expand neutral-lipid stores during lipid challenge. Defining which components of this phenotype are required for protection *in vivo*, how they interact with *APOE3*Ch mechanisms in other brain cell types, and whether these pathways can be safely induced pharmacologically will be important next steps toward translating genetic resilience into therapeutic strategies.

## Methods

### Induced pluripotent stem cells (iPSC)

Human induced pluripotent stem cell (iPSC) lines were derived from two independent donors (**Supplemental Table 1; Supplemental Figure 1**). The first donor was the *APOE33* KOLF2.1 parental line (The Jackson Laboratory, Cat. No. JIPSC1000) and the corresponding CRISPR/Cas9-edited isogenic line homozygous for *APOE3* R136S Christchurch variant (The Jackson Laboratory, Cat. No. JIPSC1262) ^76^. The second donor was the *APOE33* MC0192 parental line obtained from Mayo Clinic Jacksonville. MC0192 was subsequently CRISPR/Cas9-edited to generate an isogenic line homozygous for the R136S Christchurch variant on the *APOE3* background.

iPSC lines were maintained in mTeSR1™ medium on Cultrex-coated, tissue culture plates and passaged using Accutase™ (Thermo Fisher Scientific, Cat. No. NC946543). All lines underwent a comprehensive quality control assessment, including evaluation of pluripotency marker expression by ICC and quantitative PCR (qPCR) and analysis of chromosomal integrity by karyotyping (**Supplemental Figure 1**). *APOE* genotype and R136S editing status were confirmed by Sanger and Next-generation sequencing (**Supplemental Figure 1**). Cultures were maintained with less than 5% spontaneous differentiation and were routinely tested and confirmed to be free of mycoplasma prior to downstream differentiation.

### Generation of induced microglia cells

Human iPSCs were differentiated into microglia using a two-step protocol as previously described ^50,52^. First, HPCs were generated using the STEMdiff™ Hematopoietic Kit (STEMCELL Technologies, Cat. #05310) according to the manufacturer’s instructions. iPSCs were detached using ReLeSR™ (STEMCELL Technologies, Cat. #05872), passaged in mTeSR™1 supplemented with the ROCK inhibitor Y-27632 dihydrochloride (STEMCELL Technologies, Cat. #72302), and plated at approximately 20-40 aggregates per well. On day 0, cells were transferred to Medium A from the STEMdiff Hematopoietic Kit to direct differentiation toward the mesodermal lineage. On day 3, Medium A was replaced with Medium B, and cells were maintained for an additional 10 days. HPCs were harvested on day 12 for microglial differentiation, cryopreservation, or quality control assessment by flow cytometry for established HPC markers (**Supplemental Figure 2**).

For microglial differentiation, cryopreserved HPCs were thawed into DMEM/F12 (Sigma-Aldrich, Cat. No. D837) containing 5% fetal bovine serum (FBS) and centrifuged at 300 × g for 6 minutes at room temperature (RT). Cells were resuspended in microglia differentiation medium consisting of DMEM/F12 supplemented with 2X insulin–transferrin–selenite (Gibco, Cat. No. 41400-045), B-27 Supplement (50X; 1:25 dilution; Life Technologies, Cat. No. 17504-044), N-2 Supplement (100×; 1:200 dilution; Thermo Fisher Scientific, Cat. No. 14502001), GlutaMAX™ (1X; Thermo Fisher Scientific, Cat. No. 11440050), 400 µM monothioglycerol (Sigma-Aldrich, Cat. No. M1753), and 5 µg/mL human insulin (Sigma-Aldrich, Cat. No. I2643). Medium was freshly supplemented with maintenance cytokines, including 100 ng/mL interleukin-34 (IL-34; PeproTech, Cat. No. 200-3), 50 ng/mL transforming growth factor–β1 (TGF-β1; PeproTech, Cat. No. 100-21), and 25 ng/mL macrophage colony-stimulating factor (M-CSF; PeproTech, Cat. No. 300-25). The day of HPC plating was designated day 0 of microglial differentiation. Cells were maintained in 6-well plates and replated onto freshly Cultrex-coated plates on days 6, 12, and 18, with split ratios adjusted according to cell density. On day 25 post-HPC differentiation, cultures were transitioned to microglia differentiation medium supplemented with maturation cytokines, including 100 ng/mL CD200 (Novoprotein, Cat. No. C311) and 100 ng/mL CX3CL1 (PeproTech, Cat. No. 300-31). Mature iMGs were harvested on day 28 post-HPC differentiation for all experiments described in this study.

### Assessment of HPC and iMG expression makers by flow cytometry

To assess microglial cell surface marker expression, day 28 iMGs were collected and 100,000 cells per sample were analyzed by flow cytometry. Cells were incubated with Zombie Aqua™ Fixable Viability Dye (BioLegend, Cat. No. 423102; 1:1000 dilution) in PBS for 20 minutes at RT in the dark, followed by washing with FACS buffer (PBS containing 2% FBS and 2 mM EDTA). To block Fc receptor-mediated nonspecific binding, cells were incubated with anti-human CD16/CD32 antibody for 10 minutes on ice. Cells were then stained with fluorophore-conjugated antibodies against surface markers, including CD11b (PE/Cyanine7, Biolegend, Cat#101216), CD45 (Alexa Fluor 700, Biolegend, Cat#304024), HLA-DR (PE-CF 594, BD Horizon, Cat#562304), P2RY12 (PE, BioLegend, Cat#392104), CX3CR1 (BV421, BioLegend, Cat#341620), CD91 (LRP1) (PE, Invitrogen, Cat#12-0919-42), TREM2 (APC, R&D, Cat#FAB17291A), AXL (Alexa Fluor 488, R&D, Cat#FAB9919A), MERTK (BV711, BioLegend, Cat#367619), and CD369 (CLEC7A) (PerCP-eFluor 710, Invitrogen, Cat#46985642) for 20 minutes at 4 °C in the dark. Following staining, cells were washed with FACS buffer and resuspended for acquisition. Data were acquired on a BD X-20 Analyzer and analyzed using FlowJo software (version 10.10.0). Viable singlet cells were identified before assessment of microglial marker expression, and surface protein abundance was quantified by median fluorescence intensity (MFI) where indicated.

### RNA sequencing

On Day 40 of microglia differentiation, iMGs were washed and collected in Qiazol lysis reagent (Qiagen, Cat#79306). Total RNA was extracted from iMGs using the RNeasy Mini Kit (Qiagen, Cat#74104) according to the manufacturer’s instructions. RNA integrity and quality were assessed using either an Agilent Bioanalyzer or Agilent 4200 TapeStation system. Libraries were prepared using the Ribo-Zero™ rRNA depletion kit (Illumina–EpiCentre) to enrich for non-ribosomal RNA species. Sequencing was performed on an Illumina NovaSeq 6000 platform using paired-end reads with a read length of 150 bp. Raw sequencing reads were aligned and quantified against the Ensembl release 101 primary genome assembly using Illumina DRAGEN Bio-IT Platform software (version 3.9.3.8) on an on-premises high-performance computing server. RNA-seq reads were aligned to Human Ensembl GRCh38.113 primary assembly with STAR version 2.7.11b. Gene counts were derived from the number of uniquely aligned unambiguous fragments using featureCounts from the Subread package (version 2.0.8).

### Principal component and differential expression analysis

Transcriptomic analyses were performed on 15,917 protein-coding genes that met the following quality control criteria: exclusion of genes with zero-count reads in more than 50% of samples, and retention of genes with counts per million (CPM) greater than 0.1 in at least 10% of samples. PCA was conducted using the 500 most variable genes, as determined from regularized logarithm-transformed (rlog) count data ^77^. PCA and volcano plots were generated using the ggplot2 package (version 4.0.2) in R ^78^. Differential gene expression analysis was performed using DESeq2 (version 1.38), with donor and mutation status included as covariates in the statistical model. Statistical significance was assessed using both unadjusted *p*-values (*p* < 0.05) and Benjamini–Hochberg-adjusted *p*-values to control the false discovery rate (FDR < 0.05; **Supplemental Table 2-4**). Genes meeting nominal significance were considered significantly differentially expressed and subsequently analyzed for pathway and gene-set enrichment using clusterProfiler (v4.18.4) ^79,80^.

### Immunocytochemistry

iMGs were plated at a density of 100,000 cells on Cultrex-coated coverslips on day 27 post HPC generation in iMG basal medium with maintenance and maturation cytokines as described above. Cells were fixed accordingly by adding paraformaldehyde (PFA, Electron Microscopy Sciences, Cat#15710) directly to the culture medium to a final concentration of 4% and incubating for 20 minutes at RT. Cells were washed three times with 1x DPBS, permeabilized with 0.5% Triton-X100 (Signma Aldrich; Cat#T8787) in DPBS for 20 minutes, and blocked for 1 hour at RT in DPBS containing 3% BSA and 0.3% Triton-X100. Primary antibodies were diluted in blocking buffer overnight at 4°C. The following day, cells were washed three times for 10 minutes each with DPBS and incubated with the appropriate fluorophore-conjugated secondary antibodies in blocking buffer for 1 hour at RT in the dark. Cells were washed three times for 10 minutes each with DPBS, mounted onto slides using Fluromount-G (Invitrogen; Cat#00-4958-02), and stored at 4 °C before imaging.

Images were acquired using a Nikon AX-R confocal microscope equipped with an NSPARC detector in SR mode, 8k Galvano scanner, and 60x oil-immersion objective. Images were collected at 1024×1024-pixel resolution using 4.6x digital zoom, 1 integration, and 0.4ms dwell time. Z-stacks were acquired at Nyquist sampling with 0.15uM step size to enable accurate 3D reconstruction. Images were deconvolved in NIS-Elements using blind 3D deconvolution over 20 iterations. Acquisition settings were held constant across experimental groups within each experiment.

Primary antibodies were used at the following dilutions in this study: goat anti-IBA1 (1:500, Abcam, Cat#ab5076), rabbit anti-TMEM119 (1:100, Abcam, Cat#ab185333), rabbit-PLIN2, rabbit anti-LAMP1 D2D11 (1:100, Cell Signaling Technology, Cat#2775), mouse anti-LAMP1 (1:100, Cell Signaling Technology, Cat#15665S). Secondary antibodies included: donkey anti-goat IgG Alexa Fluor 488 (Invitrogen, Cat#A12379), donkey anti-rabbit IgG Alexa Fluor 488 (Invitrogen, Cat#A21206), donkey anti-mouse IgG Alexa Fluor 555 (Invitrogen, Cat#A31570). Nuclear stain (Hoechst) was used at the dilution of 1:1000 (Invitrogen, Cat#H1399). Conjugated probes were used at the following dilutions: Alexa Fluor Plus 488 Phalloidin (1:1000, Invitrogen, Cat#A12379) and BODIPY 493/503 (Invitrogen, Cat#D3922).

Quantification was performed using Imaris (v10.2). A 3D Cell module was applied in batch to all images within each experiment, indicating the cytoplasm (IBA1, Surface module), nucleus (Hoescht, Surface module), and LAMP1 or BODIPY vesicles (Spot module). Vesicle number, mean volume per cell, mean diameter per cell, and mean distance to nucleus were calculated where indicated. Total BODIPY intensity was measured per cell and normalized to cell volume.

### Immunoblotting

Protein was isolated from iMGs using 1× RIPA lysis buffer (150 mM NaCl, 1% NP-40, 0.5% sodium deoxycholate, 0.1% SDS, 50 mM Tris-HCl, pH 7.4) supplemented with protease inhibitor cocktail (1:500; Sigma-Aldrich, Cat#P3840) and phosphatase inhibitor (PhosSTOP™, Roche, Cat. No. 04906837001). Cell lysates were centrifuged at 1,400 × g for 20 minutes at 4 °C, and the clarified supernatant was collected for downstream analyses. Protein concentration was then defined using a bicinchoninic acid (BCA) assay (Pierce™ BCA Protein Assay Kit, Thermo Fisher Scientific, Cat#23225). Equal amounts of protein (20 µg) were mixed with 4× Laemmli sample buffer (Invitrogen) containing 10% β-mercaptoethanol and heated at 75 °C for 10 minutes. Samples were resolved by SDS-PAGE using 4-12% Bis-Tris gels (Invitrogen) and transferred onto PVDF membranes (0.45 µm pore size). Membranes were blocked for 1 hour at RT in 3% bovine serum albumin (BSA) prepared in PBS containing 0.1% Tween-20 (PBS-T), then incubated with primary antibodies overnight at 4 °C with gentle agitation. Following three washes in PBS-T, membranes were incubated with appropriate horseradish peroxidase (HRP)-conjugated secondary antibodies for 1h at RT. Membranes were then washed three times with PBS-T and developed using Lumigen™ chemiluminescent substrate (Fisher Scientific NC0240697) or SuperSignal West Pico Plus (Thermo Fisher Scientific, Cat#3458) on a Bio-Rad ChemiDoc Imaging System.

Primary antibodies used include: rabbit anti-APOE Pan D7I9N (1:1000, Cell Signaling technologies, Cat#13366), rabbit anti-Actin (1:2000, Cell signaling technologies, Cat#4970), rabbit anti-CTSB D1C7Y (1:1000, Cell signaling, Cat# 31718), rabbit anti-CTSD (1:1000, Cell signaling technologies, Cat#2284), rabbit anti-LAMP1 (1:1000, Cell signaling technologies, Cat#9091), rabbit anti-p62 (1:1000, Cell signaling technologies, Cat# 88588S), rabbit anti-LC3b (1:1000, Cell signaling technologies, Cat#2775). Following three washes in PBS-T, membranes were incubated with appropriate horseradish peroxidase (HRP)-conjugated secondary antibodies for 1 hour at RT. Secondary antibodies used are the following: Anti-mouse IgG, HRP-linked Antibody (1:2000, Cell signaling technologies, Cat#7076S) and Anti-rabbit IgG HRP-linked Antibody (1:2000, Cell signaling technologies, Cat#7074S).

Densitometric quantification of immunoblot bands was performed using ImageJ software. The signal intensity of each target protein was first normalized to its corresponding housekeeping protein (e.g., Actin or GAPDH) to correct for variations in protein loading. To account for variability across different donors and differentiations, these loading-normalized values were subsequently normalized to the *APOE3* control samples within each respective experiment. Final data are expressed as relative fold change in protein expression compared to the *APOE3* control baseline.

### Preparation of pHrodo-conjugated human myelin and recombinant tau PFFs

Human myelin was prepared as previously described ^47,81^. Purified myelin was resuspended in 1× Hank’s balanced salt solution (HBSS) at 10 mg/mL and labeled with pHrodo Red at a 1:20 dilution, corresponding to a final dye concentration of 0.5 mM. Samples were incubated for 60 minutes at RT with agitation and protected from light. Unconjugated dye was removed by two washes with 1× HBSS, with centrifugation at 12,000 × *g* for 20 minutes at 4°C after each wash. Labeled myelin was resuspended in 1× HBSS, and protein concentration was determined by bicinchoninic acid assay. pHrodo-conjugated myelin was adjusted to 1 mg/mL, aliquoted, protected from light, and stored at -80°C until use.

Recombinant human tau preformed fibrils (tau PFFs) were labeled with pHrodo Red succinimidyl ester as previously described ^49^. Recombinant Tau-441 (2N4R, P301S) fibrils produced in baculovirus/Sf9 cells (StressMarq, Cat#SPR-471) were incubated with pHrodo Red succinimidyl ester (Thermo Fisher Scientific, Cat#P36011) in sodium bicarbonate buffer (pH 8.4) at a 1:5 dye-to-protein volume ratio overnight at RT. Unconjugated dye was removed by dialysis using a 3.5-kDa molecular-weight cutoff membrane against PBS at 4°C with repeated buffer exchanges. Following dialysis, labeled tau PFFs were dried, resuspended in sterile PBS to 42.8 µM, aliquoted, and stored at -80°C until use. Prior to treatment, tau PFF-pHrodo was thawed on ice and protected from light, then sonicated at 20A (QSonica bath sonicator) for three cycles of 30 seconds on and 30 seconds off.

### Live-cell imaging of cargo processing and lysosomal proteolytic activity

For live-cell imaging, day 27 iMGs were plated at 50,000 cells per well in Cultrex-coated 96-well plates in basal microglia differentiation medium supplemented with maintenance and maturation cytokines as described above. On day 28, fluorescent substrates were added directly to the culture medium immediately before imaging using an Incucyte S3 Live Cell Analysis System (Sartorius).

Lysosomal proteolytic activity was assessed using DQ Red BSA (1 μg/mL; Thermo Fisher, Cat#D12051), which becomes fluorescent following proteolytic cleavage, and cathepsin B activity was measured using the Magic Red Fluorescent Cathepsin B Assay Kit (1:1000; Antibodies Inc., 938). Processing and delivery of extracellular cargo to acidic compartments were assessed using pHrodo-conjugated human myelin (20ug/mL) and pHrodo-conjugated recombinant tau preformed fibrils (250 nM), prepared as described above. Prior to treatment, tau PFF-pHrodo was thawed on ice, protected from light, and sonicated in a water bath (QSonica bath sonicator) at 20 A for 30 cycles of 30 seconds on and 30 seconds off. Five fields per well were acquired hourly throughout each experiment. DQ-BSA was monitored for 24 hours, Magic Red for 12 hours, and myelin-pHrodo and tau PFF-pHrodo for 48 hours. Experiments were performed using two independent iMG differentiations across two independent donors, with 8 replicate wells per condition.

Images were analyzed using Incucyte software (v2025B). Microglial area was segmented from phase-contrast images, and probe-positive fluorescence was quantified using Surface Fit segmentation with assay-specific thresholds held constant across genotypes and treatment groups within each experiment. Fluorescent-positive area was normalized to the corresponding microglial area in each well to account for differences in cell coverage and expressed as fluorescent-positive area per microglial area. Kinetic measurements and prespecified endpoint values were analyzed using GraphPad Prism 10 (v10.0.3).

### Assessment of LC3B-LAMP1 co-localization

To assess autophagosome-lysosome convergence, iMGs were treated with rapamycin (1 µM; Enzo Life Sciences, Cat#51031-RAP-25) and bafilomycin A1 (400 nM; Fisher Scientific, Cat#50-186-9239) or an equivalent volume of DMSO vehicle for 4 hours prior to fixation. Rapamycin was used to stimulate autophagy, while bafilomycin A1 was used to inhibit lysosomal acidification and autophagic cargo degradation, providing a functional control to increase autophagic vesicle accumulation and define the dynamic range of the assay.

Following treatment, cells were fixed and processed for immunocytochemistry as described above using antibodies against LC3B, a marker of autophagic vesicles, and LAMP1, a lysosomal membrane marker. Three-dimensional confocal z-stacks spanning the full cell volume were acquired using identical imaging parameters across experimental groups. LC3B- and LAMP1-positive structures were segmented in Imaris (v10.2) using the Surface module. The Surface-Surface Colocalization XTension was then used to generate a three-dimensional surface corresponding to overlapping LC3B- and LAMP1-positive voxels. Colocalized volume was normalized to total cell volume within each field and expressed as the fraction of the LAMP1-positive compartment colocalizing with LC3B.

### Lipid droplet analysis

Neutral lipid droplets were visualized in iMGs using BODIPY 493/503 staining in combination with ICC for a microglial marker. To study lipid loading conditions, iMGs were treated with OA (20μM, Sigma Aldrich, Cat#O1383-5G) for 16 hours. Cells were fixed after treatment, permeabilized, and immunostained for IBA1 as described above. Following secondary antibody incubation and washing, cells were incubated with BODIPY 493/503 (Invitrogen, Cat#D3922; 1:1000) and diluted in PBS for 15 minutes at RT in the dark. BODIPY staining was performed as the final staining step in PBS without detergent or blocking agents. Cells were subsequently washed three times with PBS and mounted using Fluoromount-G™ (Invitrogen, Cat#00-4958-02). Images were acquired on a Nikon AX R confocal microscope equipped with NSPARC using the acquisition parameters described above. Laser power, detector gain, and other acquisition settings were held constant across genotypes and treatment conditions within each experiment.

Lipid droplets were quantified using Imaris software (Bitplane). IBA1-positive microglia were segmented using the Surface module to define individual cell volumes, and BODIPY-positive lipid droplets were identified using the Spots module based on fluorescence intensity and size thresholds established for each experiment and applied uniformly across all samples. For each cell, lipid-droplet number, mean droplet diameter, and total BODIPY fluorescence were quantified. Lipid droplets were quantified as the mean diameter of BOPIDY-positive vesicles within each cell and the number of BOPDIPY-positive vesicles per cell. All image segmentation and quantification parameters were held constant across genotypes and treatment conditions within each experiment.

### Connectivity Map analysis and compound prioritization

To identify perturbations predicted to mimic or reverse the *APOE3*Ch microglial transcriptional state, Connectivity Map (CMap) analysis was performed using differentially expressed genes identified by bulk RNA sequencing ^82^. Genes differentially expressed between *APOE3*Ch and isogenic *APOE3* microglia at a false discovery rate (FDR) <0.05 were ranked by log2 fold change. Upregulated and downregulated genes were used as the positive and negative components, respectively, of the transcriptional query submitted to the Broad Institute Connectivity Map platform (CLUE) using the LINCS L1000 perturbational reference dataset.

The *APOE*3Ch transcriptional signature was compared with reference signatures generated by small-molecule and genetic perturbations across THP-1 and U937cells. CMap connectivity scores were used to assess similarity between the *APOE3*Ch signature and each perturbational profile. Positive connectivity scores indicated perturbations predicted to reproduce the direction of the *APOE3*Ch transcriptional state, whereas negative scores indicated perturbations predicted to oppose or reverse the signature. Perturbagens were ranked according to connectivity strength and consistency, and results were grouped by mechanism of action to identify pathways and compound classes enriched among predicted *APOE3*Ch-mimicking perturbations. Candidate compounds were prioritized using a rand-based approach. CMap results from both donor query datasets were filtered to retain perturbations with positive raw connectivity scores (>0), combined, and ranked by normalized connectivity score. The 10 highest-ranked perturbational entries were reviewed for overlap with an autophagy compound toolkit and evaluated based on normalized connectivity scores, associated FDR values, FDA approved perturbations, biological relevance to autophagy and Alzheimer’s disease/neurodegeneration, and suitability for experimental testing in iMGs. This prioritization identified tranylcypromine and bexarotene for experimental validation.

### Statistical analysis

Experiments were performed using two independent donor backgrounds and at least two independent microglial differentiations unless otherwise indicated. Technical replicate wells, imaging fields, or individual cells were averaged or otherwise accounted for within each biological replicate and were not considered independent biological replicates. Where data were normalized across experiments, values were normalized to the corresponding *APOE3* control condition within the same independent differentiation. Exact biological and technical replicate numbers, statistical tests, and multiple-comparison procedures are provided in the figure legends.

Statistical analyses were performed using GraphPad Prism 10 (GraphPad Software) and R v4.2.1 unless otherwise specified. Data are presented as mean ± SEM. Statistical tests were selected according to the experimental design and are specified in the corresponding figure legends. For comparisons between two independent groups, two-tailed unpaired Student’s *t*-tests were used when the assumption of equal variance was met; Welch’s *t*-test was used when variances were unequal. For experiments involving multiple genotypes or treatment conditions, one- or two-way analysis of variance (ANOVA) was used as appropriate, followed by the indicated multiple-comparison test. Brown–Forsythe and Welch ANOVA were used for one-way comparisons when group variances were unequal. For longitudinal Incucyte experiments, time-course data were analyzed using repeated-measures or mixed-effects models to account for repeated measurements from the same wells over time. Prespecified endpoint measurements were analyzed separately as indicated in the figure legends. Statistical significance was defined as two-sided *p* < 0.05.

## Acknowledgments

We thank the individuals whose donated biospecimens contributed to the generation of the iPSC resources used in this study. We thank Torri Ball for administrative support and careful review of this study. We thank Dr. Abhi Iyer and Kylie Schache for thoughtful discussion throughout this study. We thank Nadia Miller for technical support throughout this study. This work was supported by access to equipment and resources made possible by the Hope Center for Neurological Disorders, the Neurogenomics and Informatics Center, and the Departments of Neurology and Psychiatry at Washington University School of Medicine. Confocal imaging was performed in part through the use of Washington University Center for Cellular Imaging (WUCCI) supported by Washington University School of Medicine, The Children’s Discovery Institute of Washington University and St. Louis Children’s Hospital (CDI-CORE-2015-505 and CDI-CORE-2019-813), and the Foundation for Barnes-Jewish Hospital (3770 and 4642). Confocal data was generated on a Nikon AX-R Confocal Microscope which was purchased with support from the Office of Research Infrastructure Programs (ORIP), a part of the NIH Office of the Director under grant OD030233. Research reported in this publication was supported by the Washington University Institute of Clinical and Translational Sciences grant UL1TR002345 from the National Center for Advancing Translational Sciences (NCATS) of the National Institutes of Health (NIH). Additional funding was also provided by the National Institutes of Health (U19-AG069701 [CMK,DMH,TK], RF1-NS090934 [DMH], P30-AG066444 [CMK], and F32-AG104638 [AA]). This manuscript is the result of funding in whole or in part by the National Institutes of Health (NIH). It is subject to the NIH Public Access Policy. Through acceptance of this federal funding, NIH has been given a right to make this manuscript publicly available in PubMed Central upon the Official Date of Publication, as defined by NIH. The content is solely the responsibility of the authors and does not necessarily represent the official views of the National Institutes of Health. Diagrams were generated using BioRender.com.

## Author contributions

Designed experiments: AA, CMK. Performed and analyzed experiments: AA, KAM, RZ, JM, ES, CMK. Provide reagents: ACR, DMH, TK. Provided funding: DHM, TK, CMK. Wrote the manuscript: AA, CMK. Revised and approved manuscript: AA, KAM, RZ, JM, ACR, ES, DMH, TK, CMK.

## Declaration of generative AI and AI-assisted technologies

During the preparation of this work, the authors used ChatGPT (OpenAI) to assist with manuscript editing. The authors reviewed and revised all AI-assisted content and take full responsibility for the final content of the manuscript.

## Supplemental Figures

**Supplemental Figure 1. iPSC characterization and QC.** A-D. iPSC characterization for *APOE33* control lines and *APOE3*Ch edited lines. Each iPSC line in this study was confirmed by Sanger sequencing. Immunocytochemistry was performed to confirm expression of canonical pluripotency markers. Karyotyping was assessed to confirm chromosome normality. A-B. Isogenic pair, Donor 1. A. MC0192, *APOE33*. B. MC0192. APOE3.R136S.d04, *APOE3*Ch. C-D. Isogenic pair, Donor 2. C. JIPSC1000, *APOE33.* D. JIPSC1262, *APOE3*Ch.

**Supplemental Figure 2. Microglia characterization.** A. Dotplots of CD43 and CD34 expression confirm that 99% of HPCs are double positive for CD43 and CD34. B. Dotplots of CD45 and CD11b expression confirm that 95% of iMGs are double positive CD45 and CD11b. C. PCA plot for *APOE3* controls and *APOE3*Ch iMGs across donors.

**Supplemental Figure 3. Microglial uptake receptors and amyloid beta uptake.** A-B. MFI of iMG activation markers. A. Quantification of HLADR MFI (n=12). B. Quantification of Clec7a MFI (n=12). C. Percentage of cells positive for Aβ-488 (n=12). D. MFI of Aβ-488, (n=12). E-G. MFI of iMG uptake markers. E. Quantification of AXL MFI (n=4). F. Quantification of MERTK MFI (n=5-6). G Quantification of LRP1 MFI (n=9). Two-tailed unpaired t-test with Welch’s correction; *p<0.05.

**Supplemental Figure 4. Lipid droplet confirmation** Immunocytochemistry of PLIN2 (Magenta), BODIPY (green), IBA1 (red), and nuclei (blue) in iMGs.

