## Supplementary figures and images for "*APOE3* Christchurch Promotes a Protective Microglial State Through Enhanced Lysosomal Function"

### Supplemental Figures

#### Supplemental Figure 1

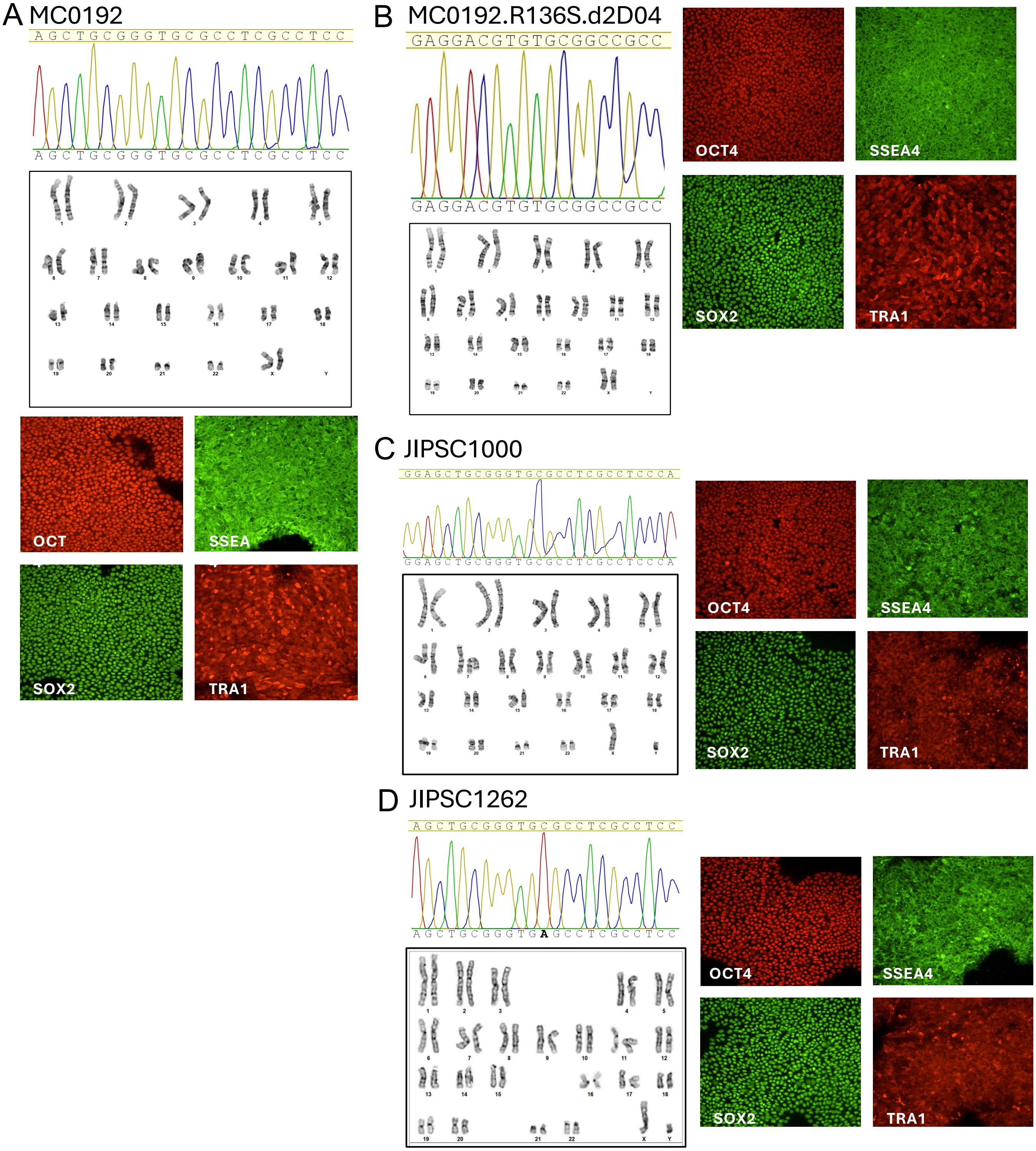

#### Supplemental Figure 2

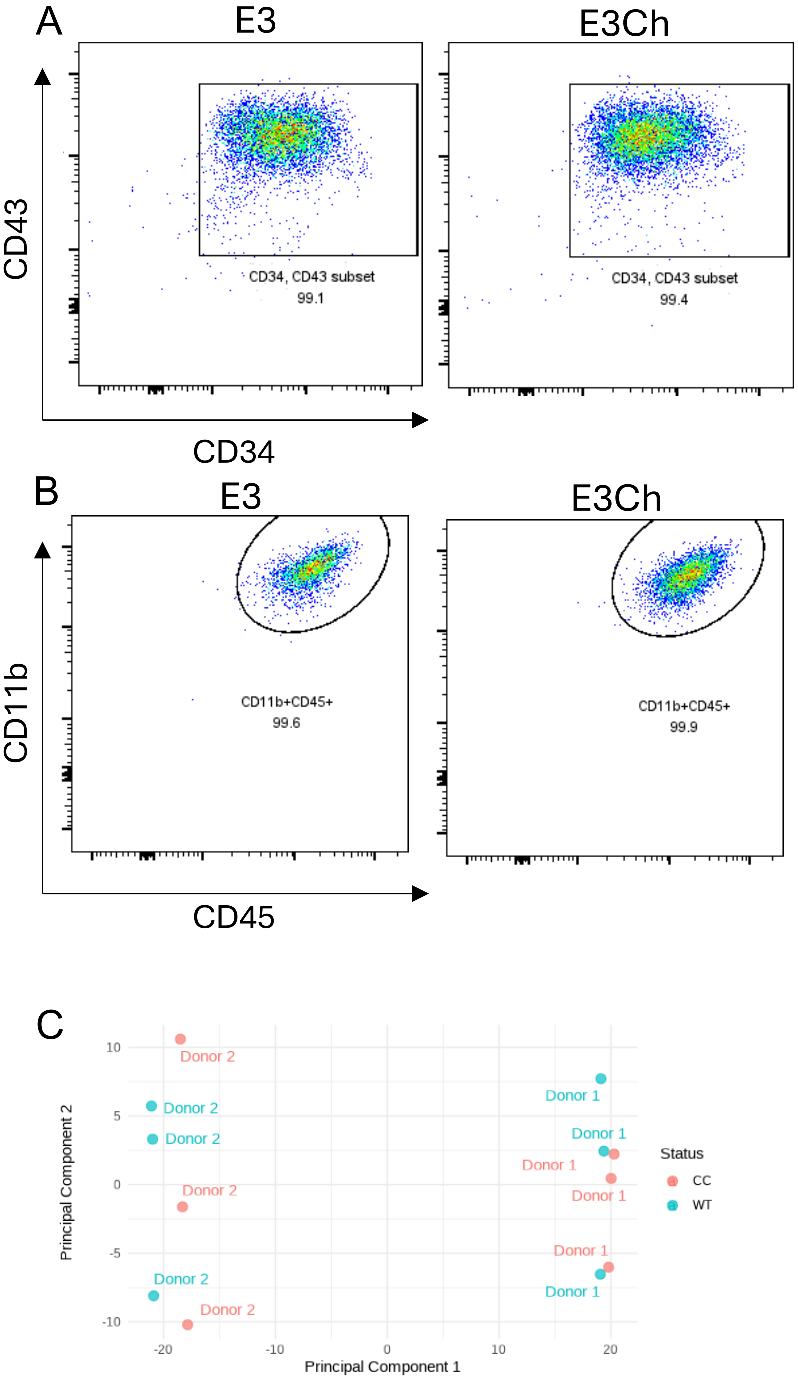

#### Supplemental Figure 3

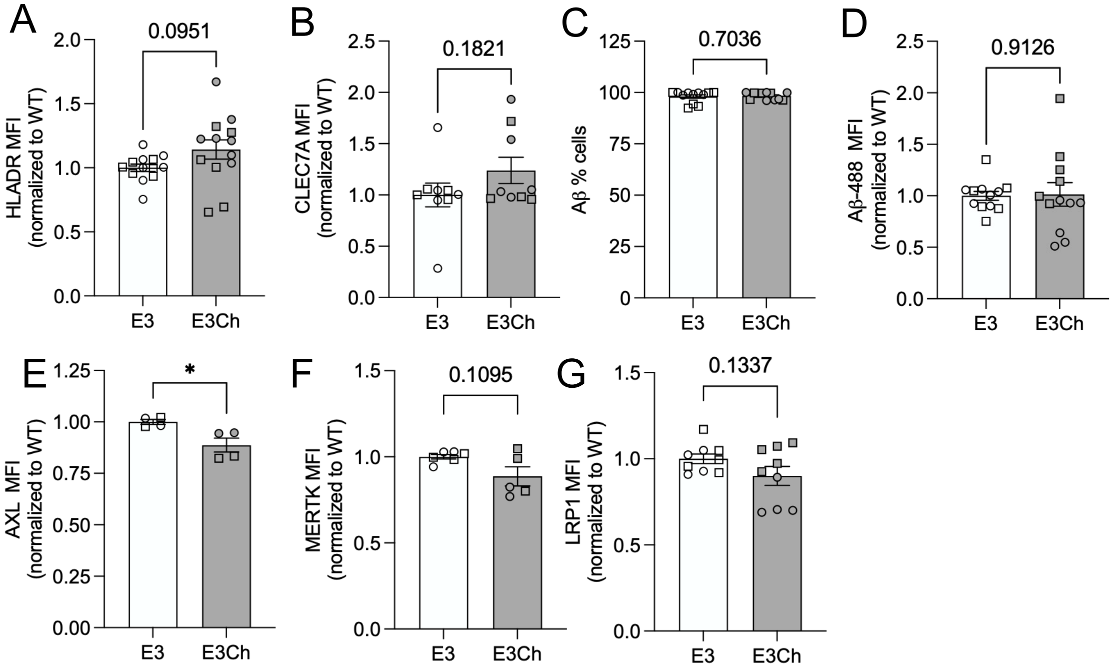

#### Supplemental Figure 4

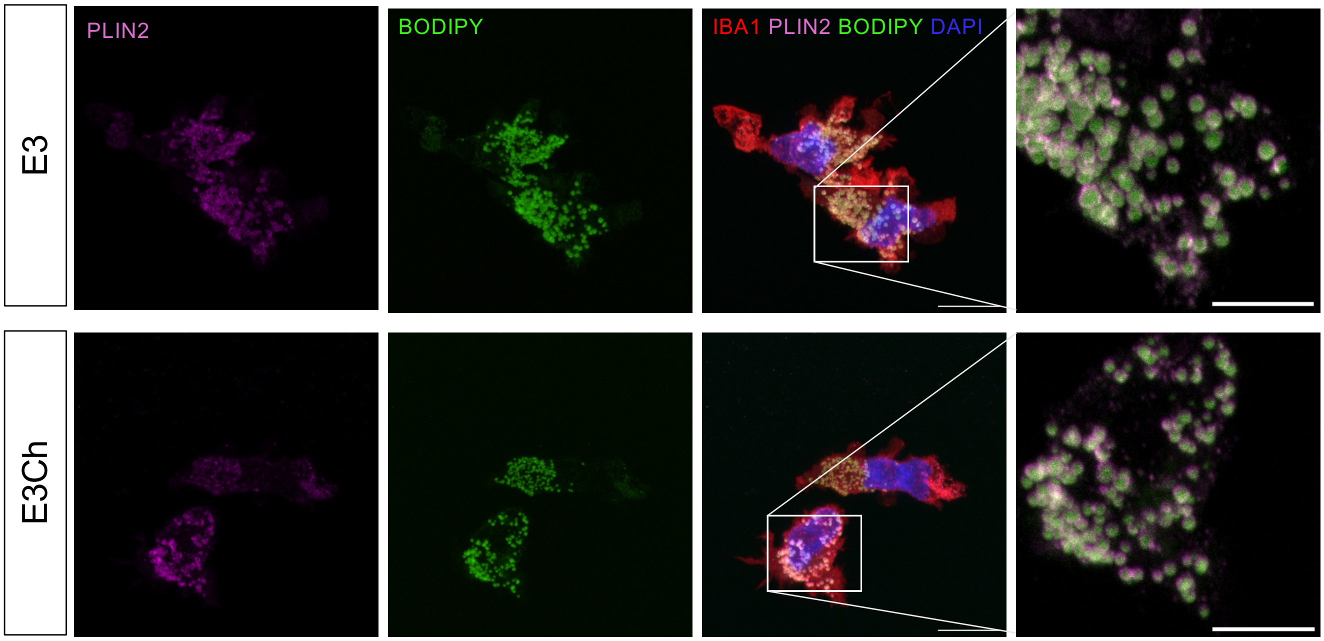
